# Three Levels of Language Comprehension in Neurodevelopmental Disorders: Implications for the Evolution of Human Cognition

**DOI:** 10.64898/2026.11.29.770015

**Authors:** Andrey Vyshedskiy

## Abstract

Prior work demonstrated that language comprehension develops stepwise through three distinct levels: (1) Command, characterized by comprehension of individual words and typically attained by 2 years-of-age; (2) Modifier, characterized by comprehension of noun–adjective combinations and typically attained by 3 years-of-age; and (3) Syntactic, characterized by comprehension of complex narratives, such as fairy tales, and typically attained by 4 years-of-age. While typically-developing children advance sequentially through the three levels, neurodevelopmental disorders, such as autism, often limit comprehension development to the Command or Modifier level. Such phenotypes have been suggested to represent disruption of evolutionarily novel, human-specific developmental processes. Accordingly, human cognitive evolution may have followed a similar progression, with the Modifier and Command levels representing earlier stages of syntactic development. Individuals who plateau at the Modifier or Command levels therefore offer a natural opportunity to characterize the broader cognitive profile associated with each level. This broader cognitive profile can then be matched to archaeological artifacts, providing a basis for estimating when each stage of language development emerged. Here, using a cohort of 62,414 autistic individuals aged 4–22 years, we describe the expressive language, arithmetic, drawing, block construction, imitation behavior, and pretend play associated with each level of syntactic development.

## Introduction

Genetic liability for autism spectrum disorder (ASD) arises primarily from the cumulative effects of thousands of common variants, each contributing a small effect ^1,2^. These numerous deleterious variants can be viewed as perturbations of biological systems that have been optimized over millions of years of evolution for social cognition and language ^3^. This naturally occurring genetic variation provides an opportunity to examine a fundamental question: as the burden of deleterious mutations increases and cognitive function declines, does the development of syntactic comprehension slow gradually, or does it become arrested at discrete developmental stages?

To address this question, our group studied over 100,000 individuals with neurodevelopmental disorders ^4–8^. Such a large cohort, encompassing individuals with mild to severe language and cognitive impairments, provided an opportunity to examine the effects of a wide range of genetic liability. Our analyses revealed three distinct developmental stages and demonstrated that individuals with neurodevelopmental conditions may remain at earlier stages for years or throughout life ^7^. These stages were remarkably consistent across gender, native language, country, parental education, and diagnostic categories (e.g., ASD, mild language delay, apraxia, Specific Language Impairment, Sensory Processing Disorder, Social Communication Disorder, Down Syndrome, ADHD) ^4–8^:

1. The Command Phenotype. Individuals plateauing at this stage are limited to comprehension of single words.
2. The Modifier Phenotype. Individuals plateauing at this stage are limited to integration of nouns with modifiers such as color, size, and number (e.g., they can correctly follow an instruction to “*Find the large green straw*” from a set of objects differing in color, size, and category).
3. The Syntactic Phenotype. Individuals reaching this stage comprehend spatial prepositions, complex syntactic constructions, and narratives such as fairy tales.

Typically developing children reach the Command Phenotype by approximately 2 years of age, the Modifier Phenotype by 3 years, and the Syntactic Phenotype by 4 years of age ^9^.

These studies also found a strong correlation between ASD severity and the highest comprehension phenotype attained ^4,8^. Together, these results suggest that increasing genetic burden associated with more severe ASD ^10^ leads to catastrophic arrests of syntactic development at lower-level discrete developmental stages rather than a gradual decline in syntactic ability.

The distinctiveness of the phenotypes, particularly that of the Modifier Phenotype, may seem unclear or counterintuitive for several reasons. (1) There is confusion about what it means to possess the Modifier Phenotype. Critically, the Modifier Phenotype involves more than just understanding adjectives; it reflects the ability to comprehend *combinations* of nouns with adjectives—for example, to follow an instruction such as “*Find the small green straw*” from a set of straws, Lego pieces, and pencils of different sizes and colors. Some nonhuman primates have demonstrated the ability to understand words denoting colors and objects ^11,12^, but no animal has been shown to understand the combinatorial meaning of these words as required by the task described above. In other words, while the Command Phenotype can be trained in nonhuman primates, they appear unable to acquire the Modifier Phenotype. This makes the Modifier Phenotype the simplest comprehension phenotype that appears to be uniquely human and therefore particularly relevant to understanding the evolution of language.

(2) A permanent intermediate phenotype between the Command and Syntactic Phenotypes has not been widely anticipated ^13,14^, resulting in the absence of established terminology. Terms such as *propositional*, *compositional*, *Merge,* and *grammatical* may be adequate for distinguishing between the Command and Syntactic Phenotypes, but they fail to differentiate the Modifier and Syntactic Phenotypes because they apply to both. A *propositional* sentence is a declarative statement whose truth can be evaluated. Sentences such as “The sky is blue,” “The sky is red,” and “The sky is black” are propositional and can be understood by individuals with both the Modifier and the Syntactic Phenotypes. Similarly, the term *compositional* refers to the principle that the meaning of a complex expression is derived from the meanings of its individual parts and the rules by which they are combined; thus, it applies to phrases such as “red apple,” whose meaning can be understood by individuals with both the Modifier and the Syntactic Phenotypes. Likewise, the linguistic operation *Merge* combines two elements into a larger hierarchical unit. *Merge* applies both to modifier–noun combinations such as “red apple” and to syntactic structures involving spatial prepositions, verb tenses, or possessive pronouns. Consequently, the concept of *Merge* does not distinguish the Modifier Phenotype from the Syntactic Phenotype.

Finally, the term *grammatical* includes features such as inflections used in superlatives (e.g., “big” → “biggest”), which can also be comprehended by individuals with both the Modifier and the Syntactic Phenotypes. Therefore, none of these commonly used linguistic terms adequately differentiates the Modifier Phenotype from the Syntactic Phenotype.

(3) Our everyday experience is shaped primarily by observations of typically developing children, in whom language development appears linear. This impression arises for three main reasons. First, attentional resources develop gradually, giving the appearance of continuous syntactic improvement. Second, many linguistic concepts are introduced sequentially rather than when children first become capable of understanding them. For example, children can understand basic numerical concepts by around three years of age, yet many families do not introduce numbers until later. Third, both in everyday interactions and in research settings, syntactic comprehension is commonly inferred from the presence of syntactic elements in speech and the overall complexity of expressive language rather than being assessed directly. This practice can overestimate a child’s level of syntactic comprehension because syntactic elements may simply be memorized speech patterns rather than evidence of genuine syntactic understanding ^15–21^.

(4) Research on the Modifier Phenotype is currently limited to a series of publications by the same authors. Although Munson et al. ^22^ previously identified a latent phenotype with features resembling the Modifier Phenotype, including a mean nonverbal IQ of approximately 70, they classified participants using Mullen verbal and nonverbal IQ scores rather than measures of syntactic comprehension. Consequently, the relationship between their latent phenotype and the Modifier Phenotype remains unconfirmed.

(5) Mainstream language assessments do not specifically evaluate Modifier-level comprehension. For example, the widely used *Preschool Language Scales–Fifth Edition* (PLS-5, normed from birth to 8 years of age) ^23^ does not separately assess Modifier-level noun–adjective combinations. Even Syntactic-level comprehension is assessed only sparsely. Item 39 is the only test item requiring children to follow simple Syntactic-level instructions (“Put the Mr. Bear [under the table | in back of | next to you | in front of me]”). By contrast, Item 46 is considerably more complex, requiring comprehension of a sentence containing a subordinate clause (“While walking home, Nancy saw a dog with white spots”). Item 32 (“Take the blanket off Mr. Bear;” “Put the box on the Table;” “Put Ms. Duck in the box”) may appear to assess syntax, but children can respond correctly by relying on routinized pragmatic action patterns rather than by understanding the syntactic structure of the sentences. Consequently, scores from the PLS-5 and most other mainstream assessments cannot reliably distinguish individuals with the Modifier Phenotype from those with the Syntactic Phenotype; two individuals with similar total scores could exhibit different phenotypes. In contrast, the few standardized instruments specifically designed to evaluate syntactic comprehension, such as the Token Test and the Language Phenotype Assessment (LPA), are rarely used and remain largely unfamiliar to clinicians and researchers ^9,24–26^.

(6) The format of an assessment can blur the boundary between the Modifier and Syntactic Phenotypes. For example, children with ASD and attention deficit disorder often have difficulty responding by pointing to pictures rather than manipulating tangible objects ^27^. Consequently, picture-based assessments may underestimate syntactic comprehension by introducing additional attentional demands, causing individuals to fail more complex syntactic items for reasons unrelated to their syntactic abilities.

(7) Individuals with seizures or sleep disturbances often exhibit variable syntactic comprehension ^4^. Their ability to comprehend syntactically complex language may fluctuate from day to day depending on seizure activity and the quality of the previous night’s sleep. Consequently, the distinction between the Modifier and Syntactic Phenotypes is less pronounced in these individuals than in those without these conditions. For this reason, only participants without seizures or moderate-to-severe sleep problems were included in this study.

(8) Children with neurodevelopmental conditions younger than 10 years of age may still be transitioning between phenotypes ^7^. Therefore, studies of predominantly younger children may include too many individuals in transition and too few with a stable phenotype to reveal clear boundaries between the Modifier and Syntactic Phenotypes.

(9) Studies of adolescents and adults are not confounded by transitions between phenotypes, but they present a different challenge: responses to certain sentence structures may become routinized ^24^. Such routinized responses can be mistaken for genuine syntactic comprehension. To minimize this risk, assessments of syntactic comprehension should include a variety of sentence structures that are unlikely to have been learned as fixed response patterns. Instructions presented in non-canonical word orders (e.g., “In the blue cup, put the green cup”) represent one such category ^9,28^.

(10) Another reason that the Modifier Phenotype can be counterintuitive to linguists is that traditional linguistic frameworks do not always incorporate the neurobiological constraints underlying syntactic comprehension. Neuroscientific studies indicate that syntactic comprehension depends on fronto-temporal and fronto-parietal white matter pathways, including the arcuate fasciculus and superior longitudinal fasciculus, collectively known as fronto-posterior tracts ^29–33^ (Figure 1). In nonhuman primates, these pathways are substantially shorter and, at most, connect homologs of Broca’s and Wernicke’s areas, leaving much of the lateral prefrontal cortex (LPFC) disconnected from the posterior cortex, including temporal and parietal cortical regions ^34^. Following the divergence of the human and chimpanzee lineages approximately six million years ago, these pathways underwent substantial elongation and expansion in volume in the human lineage. In modern humans with the Syntactic Phenotype, the entire LPFC is connected to widespread temporal and parietal cortical regions by more than 100 million heavily myelinated axons (on par with the number of axons in the corpus callosum) ^35–38^. From the perspective of brain connectivity, our ancestors likely progressed through intermediate connectivity states that may resemble those observed today in individuals with the Modifier Phenotype 30,39,40.

**Figure 1.**
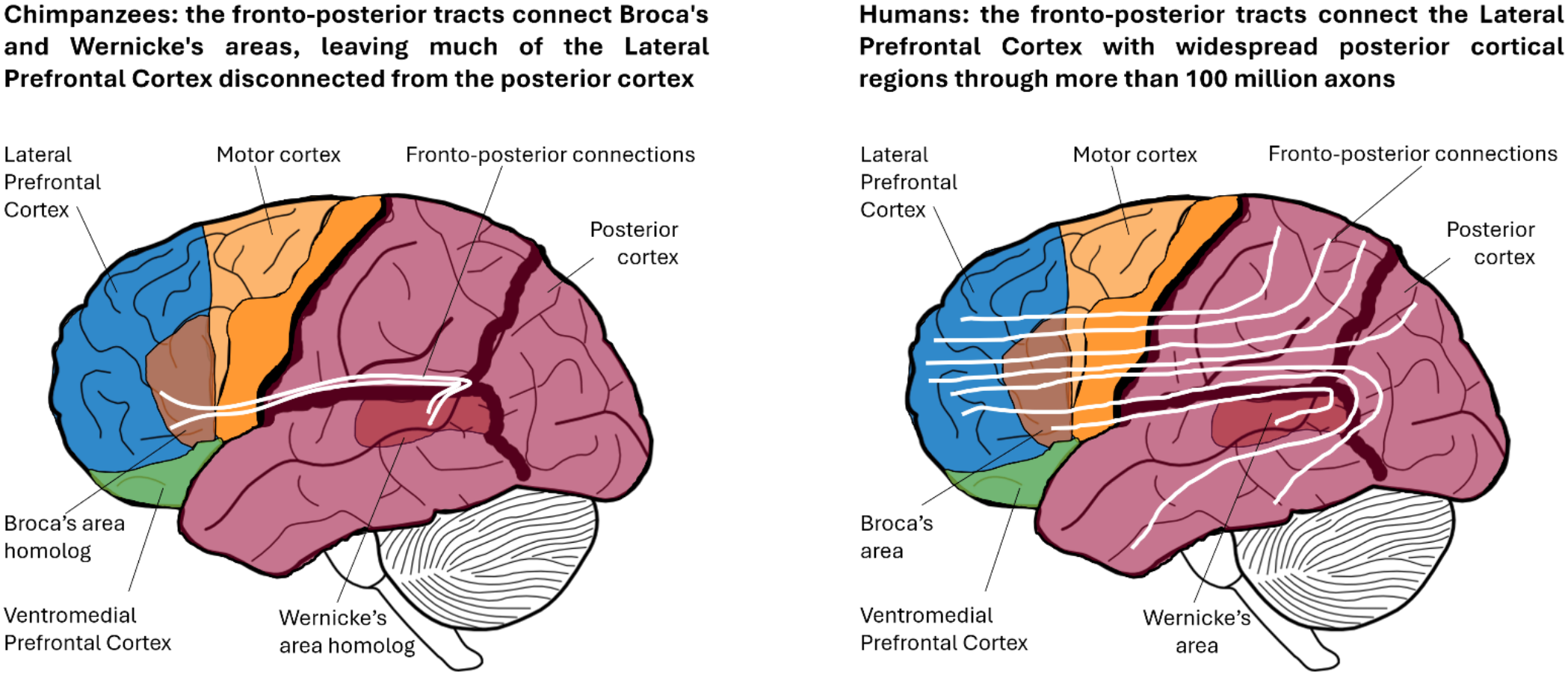
Fronto-posterior connections in humans and chimpanzees. Syntactic comprehension critically depends on fronto-posterior tracts (the arcuate fasciculus and superior longitudinal fasciculus) connecting the executive region (Lateral Prefrontal Cortex, LPFC) to the posterior cortex (which encodes sensory representations). In chimpanzees, these tracts connect only Broca’s and Wernicke’s areas, leaving much of the LPFC disconnected from the posterior cortex. Consequently, chimpanzees have substantially more limited executive control over sensory representations than humans. In humans, these tracts connect the entire LPFC (including Broca’s area) with most posterior cortical regions (including Wernicke’s area). This enables humans to exert executive control over sensory representations required for abstract reasoning and syntactic comprehension.

In line with this, Liu et al. demonstrated that the expression of synaptic genes in the human prefrontal cortex is delayed by approximately five years relative to chimpanzees (neoteny) ^41^, a developmental shift that may have enabled prolonged maturation of fronto-posterior connections, thereby extending the critical period during which first-language acquisition can occur and permitting acquisition of the Syntactic Phenotype ^42^. In ASD, however, this delay in synaptic gene expression is partially reversed, resulting in accelerated postnatal brain maturation ^3^. This accelerated developmental trajectory may limit maturation of fronto-posterior connections and shorten the critical period ^42–46^, thereby precluding many autistic individuals from acquiring the Syntactic Phenotype. Liu et al. therefore suggested that “some ASD phenotypes may represent disruption of evolutionarily novel, human-specific developmental processes” ^3^.

After splitting from chimpanzees, humans evolved a communication system unique among all living species ^47^. Despite extensive research, no consensus has emerged regarding either the timing or evolutionary trajectory of language. Proposed dates for the emergence of language range widely from 2 million to 50,000 years ago ^48–53^, and proposed evolutionary trajectories range from gradual evolution ^14,54–57^ to abrupt (saltatory) ^13,48,58,59^ emergence. One major reason for this uncertainty is that intermediate stages of language evolution cannot be observed directly in extinct hominins. If the Modifier Phenotype observed in individuals with ASD provides a model for an intermediate stage in language evolution, its comprehensive characterization is warranted. It offers a unique opportunity to investigate cognitive features that may be associated with such a transitional stage in the evolution of human language. These features could then be matched to archaeological artifacts, providing a basis for estimating when each stage of language development emerged.

## Methods

### Study Participants

The participant cohort has been described in prior work ^8^. In short, the study included a total of 62,414 participants diagnosed with autism spectrum disorder (ASD), the average age was 6.7±2.8 years (range of 4 to 22 years), 75.6% participants were males. Participants were children, adolescents, and young adults using a syntactic comprehension therapy app that was made freely available at all major app stores in September 2015 ^60–64^. The app provides various syntactic comprehension therapy exercises and is primarily used by caregivers of children with language impairments. Most of the caregivers are presumed to be parents. Once the app was downloaded, caregivers were asked to register and to provide demographic details, including the child’s diagnosis and age. Caregivers completed a 133-item questionnaire (77-item Autism Treatment Evaluation Checklist (ATEC) ^65^ (Supplementary Tables 1, 2, 3, and 4); 20-item Mental Synthesis Evaluation Checklist (MSEC) ^66^ (Supplementary Table 5); 10-item screen time checklist ^67^; 25-item diet checklist ^68^; and 1-item parent education survey) approximately every four months.

The inclusion criteria for this study remained consistent with those of previous studies ^4–6,8^: absence of seizures (which commonly result in intermittent, unstable language deficits ^69^), absence of serious and moderate sleep problems (which are also associated with intermittent, unstable language deficits ^70^), and an age range of 4 to 22 years. The lower age cutoff was chosen to ensure that all items listed in Tables 1 and 2 were developmentally appropriate for typically-developing participants ^71^. The upper age threshold was constrained by the scarcity of older participants in the cohort. Figure 2 shows the flowchart of participant selection and exclusion criteria.

**Figure 2.**
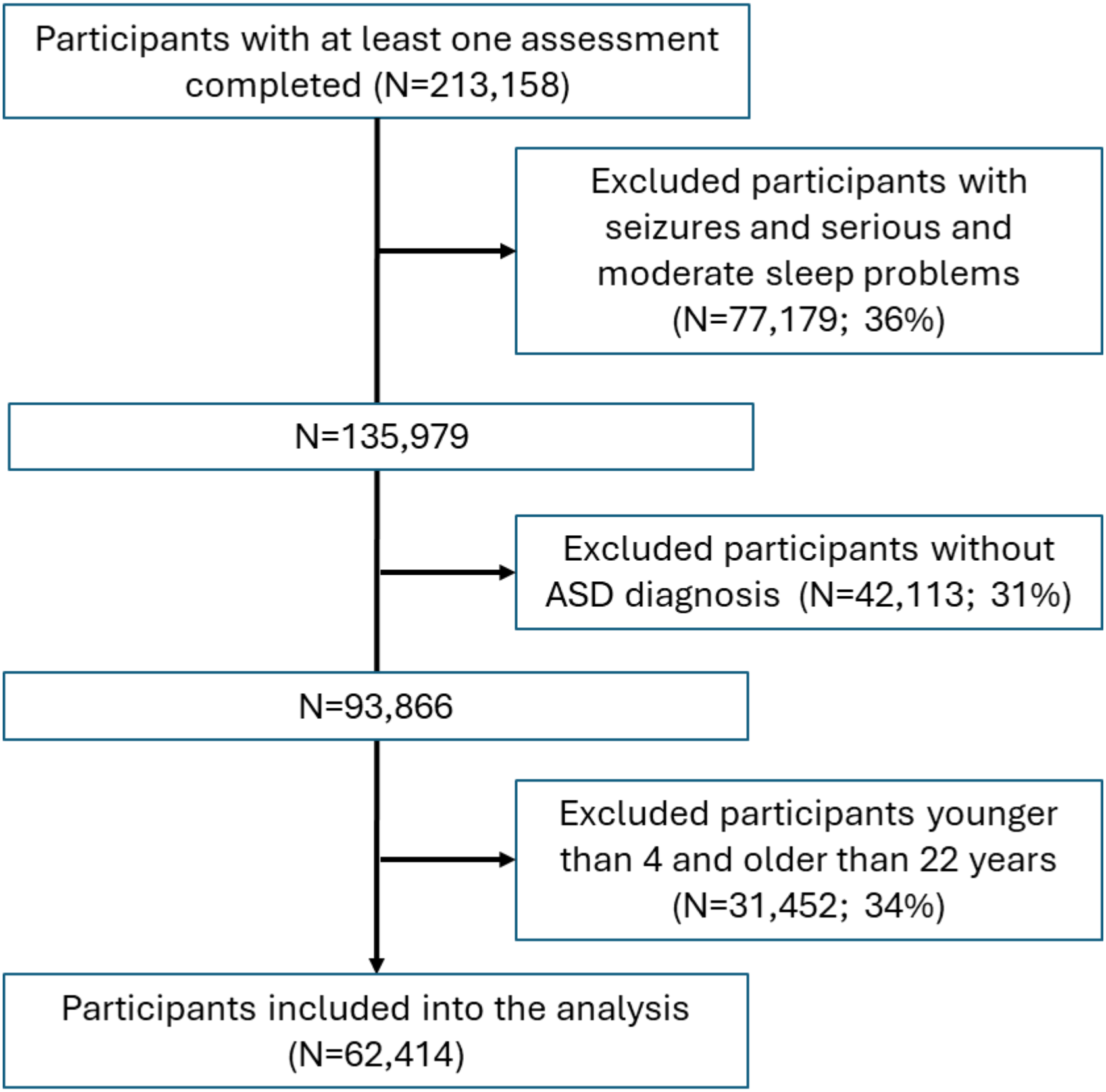
Flowchart of participant selection and exclusion criteria. Schematic representation of the study cohort selection process. From an initial sample of 213,158 participants with at least one completed assessment, participants were sequentially excluded based on the presence of seizures or moderate-to-severe sleep problems (N = 77,179; 36% of the initial sample), the absence of an ASD diagnosis (N = 42,113; 31% of the remaining participants), and age outside the 4–22-year range (N = 31,452; 34% of the remaining participants). The final cohort included 62,414 participants.

**Table 1.**
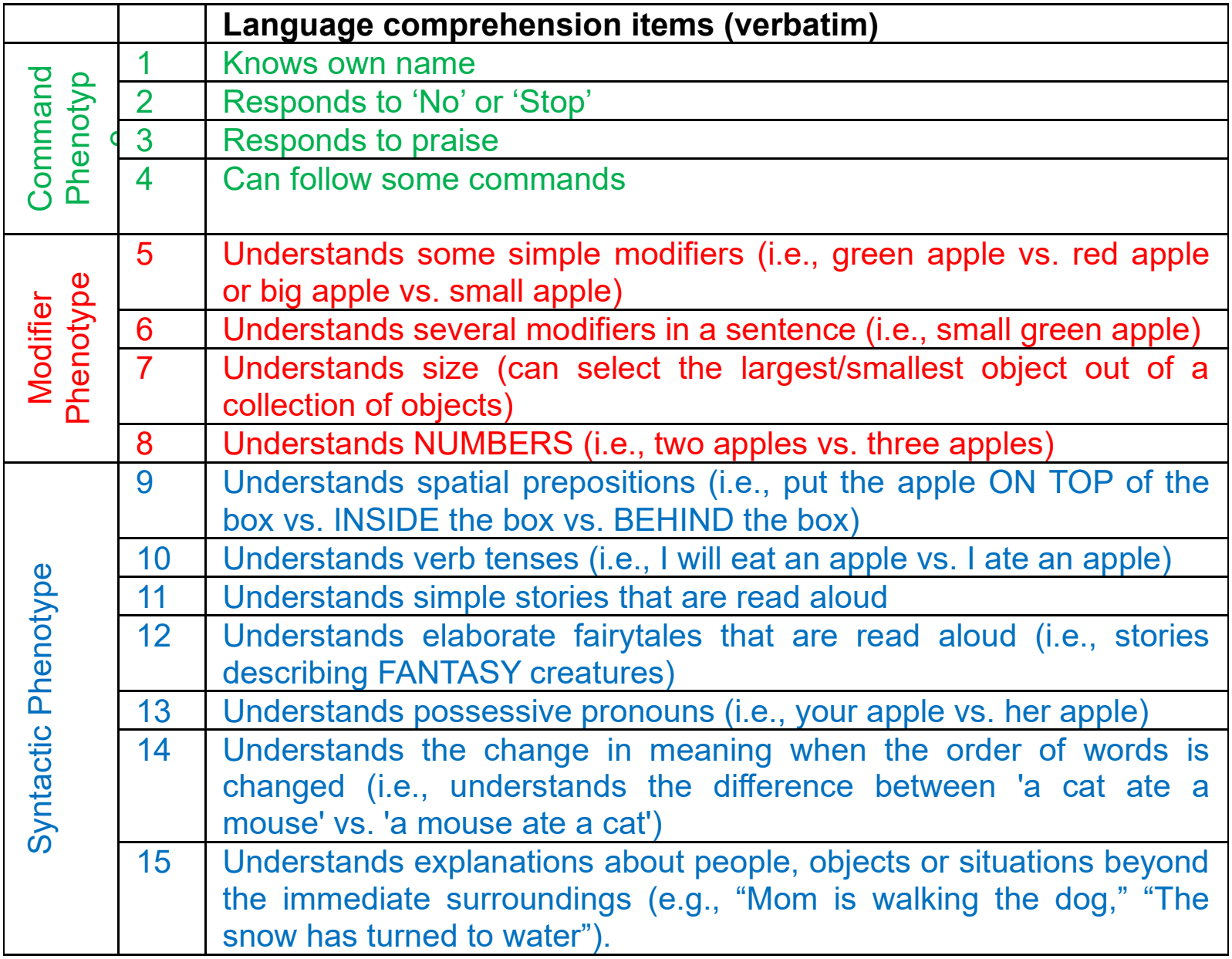
Adapted from the prior studies that identified three distinct comprehension phenotypes: Syntactic, Modifier, and Command ^4–6,8^. Language comprehension abilities in children with neurodevelopmental disorders progress in a stepwise manner from the Command → Modifier → Syntactic Phenotypes, with some children not advancing beyond the Command or Modifier stage. The table lists the parent-reported comprehension abilities that characterize each phenotype. Each item is reproduced verbatim from the original parent-report questionnaire. Abilities acquired at one stage are preserved in subsequent stages, which are defined by the emergence of additional comprehension abilities. Transitions between phenotypes are discrete rather than gradual: children do not exhibit partial acquisition of the comprehension abilities defining a phenotype.

**Table 2.** Adapted from the prior study that identified four distinct expressive language phenotypes: Nonspeaking, Single-word, Single-sentence, and Multi-sentence ^8^. Expressive language abilities in children with neurodevelopmental disorders progress in a stepwise manner from the Nonspeaking → Single-word → Single-sentence → Multi-sentence Phenotypes, with some children remaining at earlier stages for years or throughout life. The table lists the parent-reported expressive language abilities that characterize each phenotype. Each item is reproduced verbatim from the original parent-report questionnaire. Individuals with the Nonspeaking Phenotype were reported by their parents to lack all expressive abilities (Items 1–11). Those with the Single-word Phenotype were reported by their parents to possess abilities in Items 1–2. Those with the Single-sentence Phenotype were reported by their parents to possess abilities in Items 1–7. Individuals with the Multi-sentence Phenotype were reported by their parents to possess all abilities.

|  |  | **Expressive language items (verbatim)** |
|---|---|---|
| Single-Word | 1 | [My child] Can use one word at a time (No!, Eat, Water, etc.) |
|  | 2 | Knows 10 or more words |
| Single-Sentence | 3 | Can use 2 words at a time (Don't want, Go home) |
|  | 4 | Can use 3 words at a time (Want more milk) |
|  | 5 | Can use sentences with 4 or more words |
|  | 6 | Explains what he/she wants |
|  | 7 | Speech tends to be meaningful/relevant |
| Multi-Sentence | 8 | Carries on fairly good conversation |
|  | 9 | Has normal ability to communicate for his/her age |
|  | 10 | Asks meaningful questions |
|  | 11 | Often uses several successive sentences |

Caregivers were encouraged to complete evaluations every four months, and some families used the app for more than a decade, resulting in longitudinal datasets with repeated assessments. To avoid disproportionately weighting the analysis toward caregivers who completed a large number of evaluations, only a single assessment per participant was included in the study. Although either the first or the most recent evaluation could have been selected, the most recent evaluation was used for two reasons: (1) participants were older at the final assessment, helping address the relative scarcity of older participants in the dataset, and (2) language phenotypes were less likely to represent transitional developmental stages at older ages.

Caregivers were asked to report the clinician-determined diagnosis and autism severity level (mild/Level 1, moderate/Level 2, or severe/Level 3) (Table 3). Pervasive Developmental Disorder and Asperger Syndrome were combined with mild autism for analysis as recommended by DSM-5-TR ^72^. Good reliability of such parent-reported diagnosis has been previously demonstrated ^73^. Among 62,414 participants, English was spoken by 37.5%, Spanish by 30.8%, Portuguese by 10%, Italian by 8.3%, Russian by 5.4%, Chinese by 3%, German by 1.1%, French by 1.1%, Korean by 0.5%, and other by 2.3%. The education level of participants’ parents was the following: 90.9% with at least a high school diploma, 68.6% with at least college education, 35.8% with at least a master’s, and 5.6% with a doctorate.

**Table 3.** Adapted from the prior study ^8^. Participants’ diagnoses as reported by caregivers. A one-way ANOVA revealed that the average age of participants significantly increases with higher ASD severity levels (F(2, 62411) = 1019.61, p < 0.0001).

|  | **Number of Participants** | **Percent of Total** | **Age, Mean(SD)** | **Percent Males** |
|---|---|---|---|---|
| **Mild ASD** | 31072 | 49.8 | 6.3(2.4) | 73.4 |
| **Moderate ASD** | 19844 | 31.8 | 6.9(2.8) | 78.2 |
| **Severe ASD** | 11498 | 18.4 | 7.6(3.3) | 77.1 |
| **Total** | **62414** | 100.0 | **6.7(2.8)** | **75.6** |

The study was conducted in accordance with the Declaration of Helsinki ^74^. Informed consent was obtained from the caregivers of all participants. The study protocol was approved by the Biomedical Research Alliance of New York (BRANY) LLC Institutional Review Board.

### Statistics and Reproducibility

Analyses were based on the receptive language phenotypes identified in our prior work ^8^ (Table 4). In short, all fifteen available language comprehension items from the 133-item questionnaire were included in the cluster analysis (Table 1) and cluster assignment was determined using Unsupervised Hierarchical Cluster Analysis (UHCA). UHCA was performed using Ward’s agglomeration method with a Euclidean distance metric.

**Table 4.** Adapted from the prior study ^8^. Demographic characteristics of participants across the three comprehension phenotypes.

|  | **Comprehension Phenotypes** |  |  |  |
|  | **Syntactic** | **Modifier** | **Command** | **Total** |
|---|---|---|---|---|
| **Number of participants** | 10882 | 29328 | 22204 | **62414** |
| **Percent of Total** | 17.4 | 47.0 | 35.6 | **100** |
| **Age, Mean(SD)** | 6.6(2.5) | 6.6(2.7) | 6.8(3.0) | **6.7(2.8)** |
| **Percent Male** | 71.7 | 75.7 | 77.3 | **75.6** |

Receptive language phenotypes were considered the foundational developmental stages (independent variable), and we investigated whether progression through these stages was associated with the emergence of downstream abilities (dependent variables), including expressive language, drawing ability, arithmetic, and pretend play. This designation reflects the analytical framework and does not imply a direct causal relationship between receptive language phenotype and downstream abilities, both of which may be influenced by shared underlying genetic factors. The statistical analyses were designed to evaluate associations rather than causal relationships. Pearson’s chi-square (χ²) tests of independence were performed to assess the association between receptive language phenotype and each downstream ability.

To determine which specific combinations of dependent and independent variables drove the global chi-square effect, post hoc analyses were conducted using adjusted standardized residuals (adjusted z-scores). To control the family-wise Type I error rate arising from multiple comparisons across the k cells of the contingency table, a Bonferroni correction was applied. Specifically, the family-wise significance level (α = 0.05) was divided by the number of comparisons (k), yielding an adjusted significance threshold (α_adjusted_) and the corresponding critical z-value. Cells with adjusted standardized residuals exceeding this critical threshold were considered statistically significant.

Code and data can be downloaded from doi.org/10.17605/OSF.IO/2QK5B.

### Sensitivity analysis in participants aged 10 years and older

Children with neurodevelopmental conditions younger than 10 years of age may still be transitioning between comprehension phenotypes ^7^. Because the mean age of the cohort was 6.7 years, some participants classified as having the Command or Modifier Phenotype may not yet have reached their final language comprehension phenotype. To ensure that the cognitive profiles associated with each phenotype were not driven by individuals in transition, we repeated all analyses in the subgroup of participants aged 10 years and older (N = 6,650; Supplementary Table 6). Comprehension phenotype assignments were retained from the clustering analysis of the full cohort, so that each phenotype was defined identically in both analyses. For each ability, a Pearson’s chi-square test of independence was performed, and adjusted standardized residuals were evaluated using the same Bonferroni-corrected thresholds as in the main analysis.

Construction items were excluded from this analysis because they were introduced into the parent report only recently, resulting in too few participants aged 10 years and older for reliable analysis.

## Results

Analysis of developmental trajectories in individuals with neurodevelopmental disorders indicates that syntactic comprehension development typically plateaus at one of three discrete developmental stages: the Command, Modifier, or Syntactic Phenotype ^4–8^. All analyses presented below are based on the participant cohort and language phenotypes identified in our previous study ^8^. The cohort comprised 62,414 individuals with autism spectrum disorder (ASD) aged 4–22 years. The analyses below examine the associations between the three syntactic comprehension phenotypes and expressive language, drawing skills, arithmetic abilities, construction abilities, imitative behavior, and propensity for pretend play.

### Expressive language phenotypes

Our previous study identified four expressive language phenotypes in this cohort: (1) the Nonspeaking, (2) Single-word, (3) Single-sentence, and (4) Multi-sentence Phenotypes ^8^. A Pearson’s chi-square test of independence was conducted to examine the association between the three receptive language phenotypes and four expressive language phenotypes (Table 5). The association was highly significant, χ2 (6, N = 62,414) = 23321.37, p < 0.0001, indicating that expressive phenotypes vary significantly across levels of syntactic comprehension. To determine which specific combinations of receptive and expressive phenotypes contributed to this association, adjusted standardized residuals (*z*) were calculated for each cell. A Bonferroni correction was applied to control for multiple comparisons across the 12 cells, yielding a corrected significance threshold of α = 0.00417 (corresponding to a critical z-value of |z| ≥ 2.87). Z-values greater than 2.87 indicate that significantly more individuals were observed in a given cell than expected by chance, whereas z-values smaller than –2.87 indicate that significantly fewer individuals were observed than expected by chance.

**Table 5.** Summary of associations between comprehension phenotypes and expressive language phenotypes. Each cell shows the number of participants, the percentage of participants within the corresponding comprehension phenotype (column percentage), and the adjusted standardized residual (z*-*score). A Bonferroni-corrected significance threshold for the adjusted standardized residual was |z| ≥ 2.87, α_adjusted_ = 0.00417. Z-values greater than 2.87 indicate that significantly more individuals were observed in a given cell than expected by chance (these cells are displayed in bold), whereas z-values less than −2.87 indicate that significantly fewer individuals were observed than expected by chance.

|  |  | **Comprehension Phenotypes** |  |  |
|  |  | **Command** | **Modifier** | **Syntactic** |
|---|---|---|---|---|
| **Expressive<br>Language Phenotypes** | **Nonspeaking** | **N = 12133 (54.6%)<br>z = 108.12** | N = 5056 (17.2%)<br>z = –58.14 | N = 527 (4.8%)<br>z = –59.94 |
|  | **Single-word** | N = 7373 (33.2%)<br>z = –4.48 | **N = 12140 (41.4%)<br>z = 34.87** | N = 1928 (17.7%)<br>z = –40.22 |
|  | **Single- sentence** | N = 1869 (8.4%)<br>z = –68.11 | **N = 9522 (32.5%)<br>z = 45.95** | **N = 3658 (33.6%)<br>z = 25.51** |
|  | **Multi-sentence** | N = 829 (3.7%)<br>z = –51.73 | N = 2610 (8.9%)<br>z = –29.59 | **N = 4769 (43.8%)<br>z = 104.2** |

All 12 cells demonstrated highly significant deviations from the frequencies expected if receptive and expressive language phenotypes were independent. The Command Phenotype was strongly associated with the absence of expressive language. It showed significant overrepresentation in (1) the Nonspeaking category (z = 108.12; Table 5, displayed in bold) and significant underrepresentation in all three speaking phenotypes: (2) the Single-word (z = –4.48), (3) the Single-sentence (z = –68.11), and the Multi-sentence Phenotype (z = −51.73).

Conversely, the Modifier Phenotype showed an intermediate expressive profile, characterized by the Single-word and Single-sentence Phenotypes. It showed significant underrepresentation in (1) the Nonspeaking category (z = –58.14), significant overrepresentation in both (2) the Single-word (z = 34.87) and (3) the Single-sentence (z = 45.95) categories (Table 5, displayed in bold), and significant underrepresentation in (4) the Multi-sentence category (z = −29.59).

Finally, the Syntactic Phenotype was strongly associated with advanced expressive language, showing significant underrepresentation in both (1) the Nonspeaking (z = –59.94) and (2) the Single-word (z = – 40.22) categories, but significant overrepresentation in (3) the Single-sentence category (z = 25.51), and even greater overrepresentation in (4) the Multi-sentence category (z = 104.20; Table 5, displayed in bold).

### Non-figurative drawing and figurative drawing abilities

The propensity for drawing and art was assessed using three parent-report items: (1) *[My child] Does drawing, coloring, art*; (2) *[My child] Draws a VARIETY of RECOGNIZABLE images (objects, people, animals, etc.)*, and (3) *[My child] Can draw a NOVEL image following YOUR description (e.g. a three-headed horse).* Because Item (1) does not require the production of recognizable objects, it was interpreted as reflecting general drawing propensity, including non-figurative drawing, whereas Items (2) and (3) specifically assessed figurative drawing ability. Response options were “Very true,” “Somewhat true,” and “Not true.”

For each item, a Pearson’s chi-square test of independence was performed to examine the association between ability measures and comprehension phenotypes (Tables 6-8). All items showed highly significant associations: (1) non-figurative drawing (χ²(4, N = 62,414) = 6987.05, p < 0.0001), (2) drawing a variety of figurative images (χ²(4, N = 62,414) = 13103.27, p < 0.0001), and (3) description-driven figurative drawing (χ²(4, N = 62,414) = 13242.00, p < 0.0001), indicating that each ability differed substantially across comprehension phenotypes. To identify the specific phenotype–ability combinations contributing to these associations, adjusted standardized residuals (*z-*scores) were calculated for each cell and evaluated using a Bonferroni-corrected significance threshold (|z| ≥ 2.77, α_adjusted_ = 0.0056). Z-values greater than 2.77 indicate that significantly more individuals were observed in a given cell than expected by chance, whereas z-values smaller than −2.77 indicate that significantly fewer individuals were observed than expected by chance.

**Table 6.** Summary of associations between comprehension phenotypes and general drawing propensity, including non-figurative drawing, assessed using the parent-report item: *[My child] Does drawing, coloring, art.* Response options were “Very true,” “Somewhat true,” and “Not true.” Each cell shows the number of participants, the percentage of participants within the corresponding comprehension phenotype (column percentage), and the adjusted standardized residual (z*-*score). A Bonferroni-corrected significance threshold for the adjusted standardized residual was |z| ≥ 2.77, αadjusted = 0.0056. Z-values greater than 2.77 indicate that significantly more individuals were observed in a given cell than expected by chance (these cells are displayed in bold), whereas z-values less than −2.77 indicate that significantly fewer individuals were observed than expected by chance.

|  | **Command** | **Modifier** | **Syntactic** |
|---|---|---|---|
| **Very true** | N = 4433 (20%)<br>z = –61.97 | **N = 11237 (38.3%)**<br>**z = 11.41** | **N = 6791 (62.4%)**<br>**z = 63.19** |
| **Somewhat true** | **N = 9776 (44%)**<br>**z = 12.1** | **N = 12685 (43.3%)**<br>**z = 11.62** | N = 3019 (27.7%)<br>z = –30.55 |
| **Not true** | **N = 7995 (36%)**<br>**z = 56.39** | N = 5406 (18.4%)<br>z = –26.51 | N = 1072 (9.9%)<br>z = –36.28 |

The Command Phenotype showed reduced propensity for both non-figurative and figurative drawing. It showed significant underrepresentation in the “Very true” category across all three items: (1) non-figurative drawing (z = −61.97; Table 6), (2) drawing a variety of figurative images (z = −60.56; Table 7), and (3) description-driven figurative drawing (z = −45.91; Table 8).

**Table 7.** Summary of associations between comprehension phenotypes and figurative drawing assessed using the parent-report item: *[My child] Draws a VARIETY of RECOGNIZABLE images (objects, people, animals, etc.).* Response options were “Very true,” “Somewhat true,” and “Not true.” Each cell shows the number of participants, the percentage of participants within the corresponding comprehension phenotype (column percentage), and the adjusted standardized residual (z*-*score). A Bonferroni-corrected significance threshold for the adjusted standardized residual was |z| ≥ 2.77, αadjusted = 0.0056. Z-values greater than 2.77 indicate that significantly more individuals were observed in a given cell than expected by chance (these cells are displayed in bold), whereas z-values less than −2.77 indicate that significantly fewer individuals were observed than expected by chance.

|  | **Command** | **Modifier** | **Syntactic** |
|---|---|---|---|
| **Very true** | N = 731 (3.3%)<br>z = –60.56 | N = 4192 (14.3%)<br>z = –4.08 | **N = 4384 (40.3%)<br>z = 81.78** |
| **Somewhat true** | N = 2933 (13.2%)<br>z = –53.66 | **N = 9741 (33.2%)<br>z = 39.46** | **N = 3471 (31.9%)<br>z = 15.81** |
| **Not true** | **N = 18540 (83.5%)<br>z = 91.72** | N = 15395 (52.5%)<br>z = –32.2 | N = 3027 (27.8%)<br>z = –73.36 |

**Table 8.** Summary of associations between comprehension phenotypes and figurative drawing assessed using the parent-report item: *[My child] Can draw a NOVEL image following YOUR description (e.g. a three-headed horse).* Response options were “Very true,” “Somewhat true,” and “Not true.” Each cell shows the number of participants, the percentage of participants within the corresponding comprehension phenotype (column percentage), and the adjusted standardized residual (z*-*score). A Bonferroni-corrected significance threshold for the adjusted standardized residual was |z| ≥ 2.77, α_adjusted_ = 0.0056. Z-values greater than 2.77 indicate that significantly more individuals were observed in a given cell than expected by chance (these cells are displayed in bold), whereas z-values less than −2.77 indicate that significantly fewer individuals were observed than expected by chance.

|  | **Command** | **Modifier** | **Syntactic** |
|---|---|---|---|
| **Very true** | N = 159 (0.7%)<br>z = –45.91 | N = 1370 (4.7%)<br>z = –21.82 | **N = 2868 (26.4%)<br>z = 86.63** |
| **Somewhat true** | N = 892 (4%)<br>z = –62.23 | **N = 6233 (21.3%)<br>z = 30.53** | **N = 3137 (28.8%)<br>z = 38.36** |
| **Not true** | **N = 21153 (95.3%)<br>z = 82.13** | N = 21725 (74.1%)<br>z = –13.52 | N = 4877 (44.8%)<br>z = –85.84 |

Conversely, the Modifier Phenotype showed a propensity for non-figurative drawing but reduced propensity for figurative drawing. It showed significant overrepresentation in the “Very true” category for (1) non-figurative drawing (z = 11.41; Table 6, displayed in bold), but significant underrepresentation for Item (2) drawing a variety of figurative images (z = −4.08; Table 7) and Item (3) description-driven figurative drawing (z = −21.82; Table 8).

Finally, the Syntactic Phenotype showed a strong propensity for both non-figurative and figurative drawing. It showed significant overrepresentation in the “Very true” category across all three items: (1) non-figurative drawing (z = 63.19; Table 6, displayed in bold), (2) drawing a variety of figurative images (z = 81.78; Table 7, displayed in bold), and (3) description-driven figurative drawing (z = 86.63; Table 8, displayed in bold).

### Numbers and Arithmetic

The arithmetic abilities were assessed using seven parent-report items: (1) *[My child] Understands NUMBERS (i.e. two apples vs. three apples)*; (2) *[My child] Can perform simple arithmetic: 2 + 3 = ?*; (3) *[My child] Can add larger numbers: 7 + 6 = ?;* (4) *[My child] Can perform simple subtraction: 3 – 2 = ?*; (5) *[My child] Can subtract larger numbers: 15 – 7 = ?*; (6) *[My child] Can perform simple multiplication: 2 × 2 = ?*; and (7) *[My child] Can multiply larger numbers: 6 × 7 = ?* Response options were “Very true,” “Somewhat true,” and “Not true.” Of these items, Understands NUMBERS was also one of the 15 items used to define the comprehension phenotypes (Table 1). Its association with comprehension phenotype is therefore partly determined by the clustering procedure and is reported for descriptive completeness. The remaining six arithmetic items were not included in the cluster analysis and provide an independent assessment of numerical abilities.

For each item, a Pearson’s chi-square test of independence was performed to examine the association between ability measures and comprehension phenotypes (Tables 9-15). All items showed highly significant associations: (1) numbers (χ²(4, N = 62,414) = 29249.67, p < 0.0001), (2) addition of small numbers (χ²(4, N = 62,414) = 14488.58, p < 0.0001), (3) addition of larger numbers (χ²(4, N = 62,414) = 9556.83, p < 0.0001), (4) subtraction of small numbers (χ²(4, N = 62,414) = 11336.84, p < 0.0001), (5) subtraction of larger numbers (χ²(4, N = 62,414) = 7042.6, p < 0.0001), (6) multiplication of small numbers (χ²(4, N = 62,414) = 5029.6, p < 0.0001), and (7) multiplication of larger numbers (χ²(4, N = 62,414) = 3526.53, p < 0.0001), indicating that each ability differed substantially across comprehension phenotypes. To identify the specific phenotype–ability combinations contributing to these associations, adjusted standardized residuals (*z-*scores) were calculated for each cell and evaluated using a Bonferroni-corrected significance threshold (|z| ≥ 2.77, α_adjusted_ = 0.0056).

**Table 9.** Summary of associations between comprehension phenotypes and understanding of numbers assessed using the parent-report item: *[My child] Understands NUMBERS (i.e. two apples vs. three apples).* Response options were “Very true,” “Somewhat true,” and “Not true.” Each cell shows the number of participants, the percentage of participants within the corresponding comprehension phenotype (column percentage), and the adjusted standardized residual (z*-*score). A Bonferroni-corrected significance threshold for the adjusted standardized residual was |z| ≥ 2.77, α_adjusted_ = 0.0056. Z-values greater than 2.77 indicate that significantly more individuals were observed in a given cell than expected by chance (these cells are displayed in bold), whereas z-values less than −2.77 indicate that significantly fewer individuals were observed than expected by chance. Note: this item was included in the cluster analysis used to define the comprehension phenotypes (Table 1); the association is therefore not independent of phenotype assignment.

|  | **Command** | **Modifier** | **Syntactic** |
|---|---|---|---|
| **Very true** | N = 1687 (7.6%)<br>z = –128.99 | **N = 15093 (51.5%)<br>z = 45.71** | **N = 9356 (86%)<br>z = 102.62** |
| **Somewhat true** | **N = 8645 (38.9%)<br>z = 11.48** | **N = 12390 (42.2%)<br>z = 30.77** | N = 1414 (13%)<br>z = –54.96 |
| **Not true** | **N = 11872 (53.5%)<br>z = 139.97** | N = 1845 (6.3%)<br>z = –89.86 | N = 112 (1%)<br>z = –58.4 |

The Command Phenotype showed reduced understanding of numbers or arithmetic. It showed significant underrepresentation in the “Very true” category across all seven items: (1) numbers (z = −128.99; Table 9), (2) addition of small numbers (z = −73.69; Table 10), (3) addition of larger numbers (z = −55.88; Table 11), (4) subtraction of small numbers (z = −59.67; Table 12), (5) subtraction of larger numbers (z = −44.36; Table 13), (6) multiplication of small numbers (z = −37.81; Table 14), and (7) multiplication of larger numbers (z = −30.63; Table 15).

**Table 10.** Summary of associations between comprehension phenotypes and ability to add small numbers assessed using the parent-report item: *[My child] Can perform simple arithmetic: 2 + 3 = ?.* Response options were “Very true,” “Somewhat true,” and “Not true.” Each cell shows the number of participants, the percentage of participants within the corresponding comprehension phenotype (column percentage), and the adjusted standardized residual (z*-*score). A Bonferroni-corrected significance threshold for the adjusted standardized residual was |z| ≥ 2.77, α_adjusted_ = 0.0056. Z-values greater than 2.77 indicate that significantly more individuals were observed in a given cell than expected by chance (these cells are displayed in bold), whereas z-values less than −2.77 indicate that significantly fewer individuals were observed than expected by chance.

|  | **Command** | **Modifier** | **Syntactic** |
|---|---|---|---|
| **Very true** | N = 582 (2.6%)<br>z = –73.69 | **N = 5459 (18.6%)<br>z = 4.97** | **N = 5072 (46.6%)<br>z = 86.44** |
| **Somewhat true** | N = 1893 (8.5%)<br>z = –50.69 | **N = 7828 (26.7%)<br>z = 44.04** | **N = 2326 (21.4%)<br>z = 6.03** |
| **Not true** | **N = 19729 (88.9%)<br>z = 99.76** | N = 16041 (54.7%)<br>z = –39.91 | N = 3484 (32%)<br>z = –73.38 |

**Table 11.** Summary of associations between comprehension phenotypes and ability to add larger numbers assessed using the parent-report item: *[My child] Can add larger numbers: 7 + 6 = ?* Response options were “Very true,” “Somewhat true,” and “Not true.” Each cell shows the number of participants, the percentage of participants within the corresponding comprehension phenotype (column percentage), and the adjusted standardized residual (z*-*score). A Bonferroni-corrected significance threshold for the adjusted standardized residual was |z| ≥ 2.77, α_adjusted_ = 0.0056. Z-values greater than 2.77 indicate that significantly more individuals were observed in a given cell than expected by chance (these cells are displayed in bold), whereas z-values less than −2.77 indicate that significantly fewer individuals were observed than expected by chance.

|  | **Command** | **Modifier** | **Syntactic** |
|---|---|---|---|
| **Very true** | N = 403 (1.8%)<br>z = –55.88 | N = 3291 (11.2%)<br>z = –1.11 | **N = 3403 (31.3%)<br>z = 71.97** |
| **Somewhat true** | N = 1059 (4.8%)<br>z = –48.2 | **N = 5501 (18.8%)<br>z = 34.63** | **N = 1988 (18.3%)<br>z = 15.27** |
| **Not true** | **N = 20742 (93.4%)<br>z = 79.17** | N = 20536 (70%)<br>z = –26.66 | N = 5491 (50.5%)<br>z = –64.83 |

**Table 12.** Summary of associations between comprehension phenotypes and ability to subtract small numbers assessed using the parent-report item: *[My child] Can perform simple subtraction: 3 – 2 = ?* Response options were “Very true,” “Somewhat true,” and “Not true.” Each cell shows the number of participants, the percentage of participants within the corresponding comprehension phenotype (column percentage), and the adjusted standardized residual (z*-*score). A Bonferroni-corrected significance threshold for the adjusted standardized residual was |z| ≥ 2.77, α_adjusted_ = 0.0056. Z-values greater than 2.77 indicate that significantly more individuals were observed in a given cell than expected by chance (these cells are displayed in bold), whereas z-values less than −2.77 indicate that significantly fewer individuals were observed than expected by chance.

|  | **Command** | **Modifier** | **Syntactic** |
|---|---|---|---|
| **Very true** | N = 359 (1.6%)<br>z = –59.67 | N = 3385 (11.5%)<br>z = –4.02 | **N = 3808 (35%)<br>z = 80.59** |
| **Somewhat true** | N = 1169 (5.3%)<br>z = –49.96 | **N = 5930 (20.2%)<br>z = 35.68** | **N = 2156 (19.8%)<br>z = 16.1** |
| **Not true** | **N = 20676 (93.1%)<br>z = 83.9** | N = 20013 (68.2%)<br>z = –25.63 | N = 4918 (45.2%)<br>z = –72.15 |

**Table 13.**
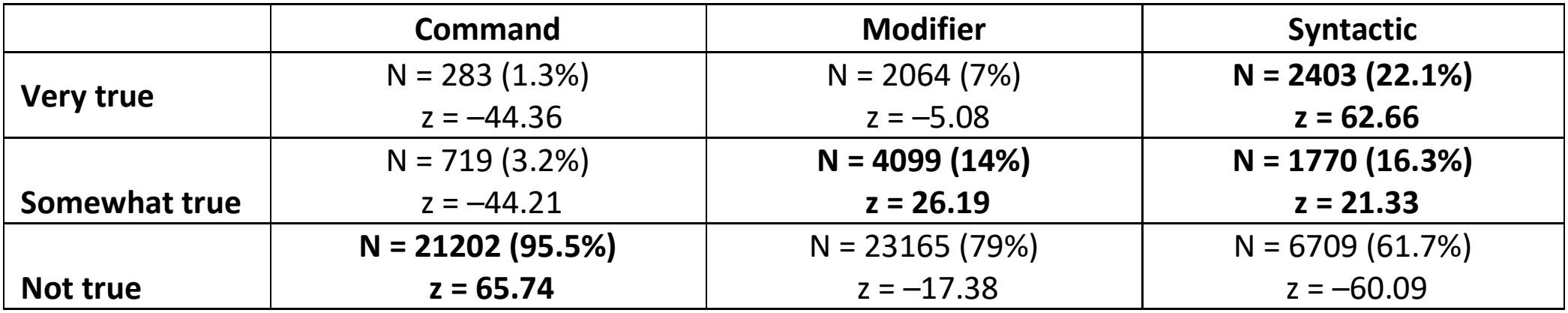
Summary of associations between comprehension phenotypes and ability to subtract larger numbers assessed using the parent-report item: *[My child] Can subtract larger numbers: 15 – 7 = ?* Response options were “Very true,” “Somewhat true,” and “Not true.” Each cell shows the number of participants, the percentage of participants within the corresponding comprehension phenotype (column percentage), and the adjusted standardized residual (z*-*score). A Bonferroni-corrected significance threshold for the adjusted standardized residual was |z| ≥ 2.77, α_adjusted_ = 0.0056. Z-values greater than 2.77 indicate that significantly more individuals were observed in a given cell than expected by chance (these cells are displayed in bold), whereas z-values less than −2.77 indicate that significantly fewer individuals were observed than expected by chance.

|  | **Command** | **Modifier** | **Syntactic** |
|---|---|---|---|
| **Very true** | N = 283 (1.3%)<br>z = –44.36 | N = 2064 (7%)<br>z = –5.08 | **N = 2403 (22.1%)<br>z = 62.66** |
| **Somewhat true** | N = 719 (3.2%)<br>z = –44.21 | **N = 4099 (14%)<br>z = 26.19** | **N = 1770 (16.3%)<br>z = 21.33** |
| **Not true** | **N = 21202 (95.5%)<br>z = 65.74** | N = 23165 (79%)<br>z = –17.38 | N = 6709 (61.7%)<br>z = –60.09 |

**Table 14.** Summary of associations between comprehension phenotypes and ability to multiply small numbers assessed using the parent-report item: *[My child] Can perform simple multiplication: 2 × 2 = ?* Response options were “Very true,” “Somewhat true,” and “Not true.” Each cell shows the number of participants, the percentage of participants within the corresponding comprehension phenotype (column percentage), and the adjusted standardized residual (z*-*score). A Bonferroni-corrected significance threshold for the adjusted standardized residual was |z| ≥ 2.77, α_adjusted_ = 0.0056. Z-values greater than 2.77 indicate that significantly more individuals were observed in a given cell than expected by chance (these cells are displayed in bold), whereas z-values less than −2.77 indicate that significantly fewer individuals were observed than expected by chance.

|  | **Command** | **Modifier** | **Syntactic** |
|---|---|---|---|
| **Very true** | N = 238 (1.1%)<br>z = –37.81 | N = 1490 (5.1%)<br>z = –7.74 | **N = 1925 (17.7%)<br>z = 57.89** |
| **Somewhat true** | N = 520 (2.3%)<br>z = –33.52 | **N = 2824 (9.6%)<br>z = 25.04** | **N = 979 (9%)<br>z = 9.36** |
| **Not true** | **N = 21446 (96.6%)<br>z = 52.08** | N = 25014 (85.3%)<br>z = –13.6 | N = 7978 (73.3%)<br>z = –47.82 |

**Table 15.** Summary of associations between comprehension phenotypes and ability to multiply larger numbers assessed using the parent-report item: *[My child] Can multiply larger numbers: 6 × 7 = ?* Response options were “Very true,” “Somewhat true,” and “Not true.” Each cell shows the number of participants, the percentage of participants within the corresponding comprehension phenotype (column percentage), and the adjusted standardized residual (z*-*score). A Bonferroni-corrected significance threshold for the adjusted standardized residual was |z| ≥ 2.77, α_adjusted_ = 0.0056. Z-values greater than 2.77 indicate that significantly more individuals were observed in a given cell than expected by chance (these cells are displayed in bold), whereas z-values less than −2.77 indicate that significantly fewer individuals were observed than expected by chance.

|  | **Command** | **Modifier** | **Syntactic** |
|---|---|---|---|
| **Very true** | N = 225 (1%)<br>z = –30.63 | N = 1090 (3.7%)<br>z = –7.78 | **N = 1428 (13.1%)<br>z = 48.88** |
| **Somewhat true** | N = 449 (2%)<br>z = –28.57 | **N = 2286 (7.8%)<br>z = 23.14** | **N = 725 (6.7%)<br>z = 5.61** |
| **Not true** | **N = 21530 (97%)<br>z = 42.83** | N = 25952 (88.5%)<br>z = –12.36 | N = 8729 (80.2%)<br>z = –37.78 |

Conversely, the Modifier Phenotype showed understanding of numbers and addition of small numbers, but no evidence of a generalized arithmetic ability. It showed significant overrepresentation in the “Very true” category for (1) numbers (z = 45.71; Table 9) and (2) addition of small numbers (z = 4.97; Table 10), while showing a modest, nonsignificant underrepresentation for (3) addition of larger numbers (z = −1.11; Table 11), and significant underrepresentation for (4) subtraction of small numbers (z = −4.02; Table 12), (5) subtraction of larger numbers (z = −5.08; Table 13), (6) multiplication of small numbers (z = −7.74; Table 14), and (7) multiplication of larger numbers (z = −7.78; Table 15).

Finally, the Syntactic Phenotype showed a strong understanding of numbers and arithmetic. It showed significant overrepresentation in the “Very true” category across all seven items: (1) numbers (z = 102.62; Table 9), (2) addition of small numbers (z = 86.44; Table 10), (3) addition of larger numbers (z = 71.97; Table 11), (4) subtraction of small numbers (z = 80.59; Table 12), (5) subtraction of larger numbers (z = 62.66; Table 13), (6) multiplication of small numbers (z = 57.89; Table 14), and (7) multiplication of larger numbers (z = 48.88; Table 15).

### Constructing structures from blocks or Lego pieces

The ability to construct structures from blocks or Lego pieces was assessed using four parent-report items: (1) *[My child] Can stack two blocks or Lego pieces together*; (2) *[My child] Can stack three blocks or Lego pieces together*; (3) *[My child] Builds simple meaningful structures using blocks or Lego pieces (e.g., a three-block house)*; *and* (4) *[My child] Builds complex meaningful structures from blocks or Lego pieces (e.g., a house with people inside, a castle, a fort).* Response options were “Very true,” “Somewhat true,” and “Not true.” Because these items were introduced into the parent report only recently, the corresponding cohort is smaller (N = 19,401).

For each item, a Pearson’s chi-square test of independence was performed to examine the association between ability measures and comprehension phenotypes (Tables 16-19). All items showed highly significant associations: (1) stacking two blocks (χ²(4, N = 19,401) = 1841.71, p < 0.0001), (2) stacking three blocks (χ²(4, N = 19,401) = 1987.57, p < 0.0001), (3) constructing simple structures (χ²(4, N = 19,401) = 3736.63, p < 0.0001), and (4) constructing complex structures (χ²(4, N = 19,401) = 3951.51, p < 0.0001), indicating that each ability differed substantially across comprehension phenotypes. To identify the specific phenotype–ability combinations contributing to these associations, adjusted standardized residuals (*z-*scores) were calculated for each cell and evaluated using a Bonferroni-corrected significance threshold (|z| ≥ 2.77, α_adjusted_ = 0.0056).

**Table 16.** Summary of associations between comprehension phenotypes and construction ability assessed using the parent-report item: *[My child] Can stack two blocks or Lego pieces together.* Response options were “Very true,” “Somewhat true,” and “Not true.” Each cell shows the number of participants, the percentage of participants within the corresponding comprehension phenotype (column percentage), and the adjusted standardized residual (z*-*score). A Bonferroni-corrected significance threshold for the adjusted standardized residual was |z| ≥ 2.77, α_adjusted_ = 0.0056. Z-values greater than 2.77 indicate that significantly more individuals were observed in a given cell than expected by chance (these cells are displayed in bold), whereas z-values less than −2.77 indicate that significantly fewer individuals were observed than expected by chance.

|  | **Command** | **Modifier** | **Syntactic** |
|---|---|---|---|
| **Very true** | N = 2816 (47%)<br>z = –28.95 | N = 6118 (62.8%)<br>z = 1.97 | **N = 3121 (84.9%)<br>z = 31.61** |
| **Somewhat true** | **N = 1895 (31.7%)<br>z = 9.96** | **N = 2938 (30.2%)<br>z = 10.27** | N = 388 (10.6%)<br>z = –24.84 |
| **Not true** | **N = 1275 (21.3%)<br>z = 30.83** | N = 683 (7%)<br>z = –17.64 | N = 167 (4.5%)<br>z = –13.82 |

The Command Phenotype showed reduced propensity for construction. It showed significant underrepresentation in the “Very true” category across all four items: (1) stacking two blocks (z = −28.95; Table 16), (2) stacking three blocks (z = −29.68; Table 17), (3) constructing simple structures (z = −36.60; Table 18), and (4) constructing complex structures (z = −32.85; Table 19).

**Table 17.** Summary of associations between comprehension phenotypes and construction ability assessed using the parent-report item: *[My child] Can stack three blocks or Lego pieces together.* Response options were “Very true,” “Somewhat true,” and “Not true.” Each cell shows the number of participants, the percentage of participants within the corresponding comprehension phenotype (column percentage), and the adjusted standardized residual (z*-*score). A Bonferroni-corrected significance threshold for the adjusted standardized residual was |z| ≥ 2.77, α_adjusted_ = 0.0056. Z-values greater than 2.77 indicate that significantly more individuals were observed in a given cell than expected by chance (these cells are displayed in bold), whereas z-values less than −2.77 indicate that significantly fewer individuals were observed than expected by chance.

|  | **Command** | **Modifier** | **Syntactic** |
|---|---|---|---|
| **Very true** | N = 2779 (46.4%)<br>z = –29.68 | N = 6122 (62.9%)<br>z = 2.73 | **N = 3111 (84.6%)<br>z = 31.5** |
| **Somewhat true** | **N = 1777 (29.7%)<br>z = 7.7** | **N = 2892 (29.7%)<br>z = 11.6** | N = 386 (10.5%)<br>z = –23.87 |
| **Not true** | **N = 1430 (23.9%)<br>z = 33.92** | N = 725 (7.4%)<br>z = –19.71 | N = 179 (4.9%)<br>z = –14.82 |

**Table 18.** Summary of associations between comprehension phenotypes and construction ability assessed using the parent-report item: *[My child] Builds simple meaningful structures using blocks or Lego pieces (e.g., a three-block house).* Response options were “Very true,” “Somewhat true,” and “Not true.” Each cell shows the number of participants, the percentage of participants within the corresponding comprehension phenotype (column percentage), and the adjusted standardized residual (z*-*score). A Bonferroni-corrected significance threshold for the adjusted standardized residual was |z| ≥ 2.77, α_adjusted_ = 0.0056. Z-values greater than 2.77 indicate that significantly more individuals were observed in a given cell than expected by chance (these cells are displayed in bold), whereas z-values less than −2.77 indicate that significantly fewer individuals were observed than expected by chance.

|  | **Command** | **Modifier** | **Syntactic** |
|---|---|---|---|
| **Very true** | N = 1331 (22.2%)<br>z = –36.6 | N = 3949 (40.5%)<br>z = –3.06 | **N = 2796 (76.1%)<br>z = 47.04** |
| **Somewhat true** | N = 1795 (30%)<br>z = –4.28 | **N = 3846 (39.5%)<br>z = 22.04** | N = 593 (16.1%)<br>z = –23.07 |
| **Not true** | **N = 2860 (47.8%)<br>z = 45.55** | N = 1944 (20%)<br>z = –19.96 | N = 287 (7.8%)<br>z = –28.22 |

**Table 19.**
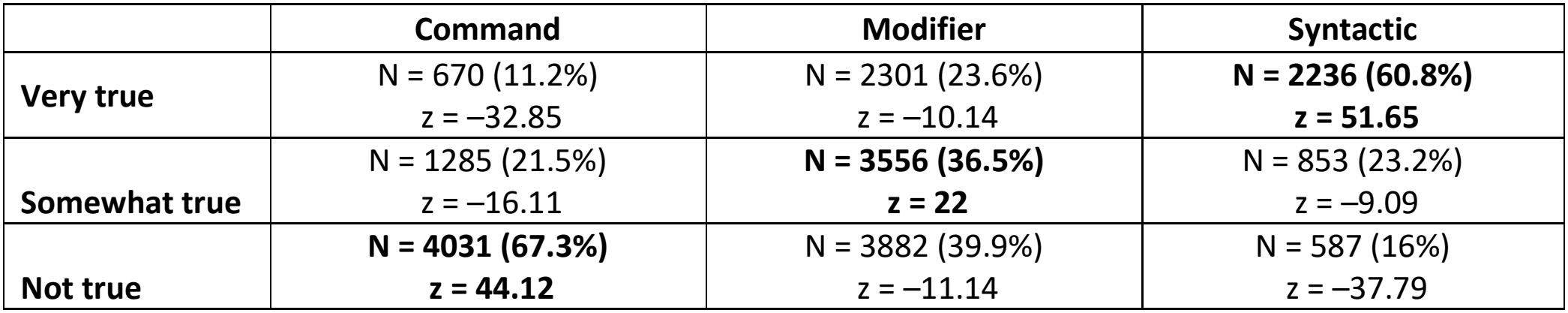
Summary of associations between comprehension phenotypes and construction ability assessed using the parent-report item: *[My child] Builds complex meaningful structures from blocks or Lego pieces (e.g., a house with people inside, a castle, a fort).* Response options were “Very true,” “Somewhat true,” and “Not true.” Each cell shows the number of participants, the percentage of participants within the corresponding comprehension phenotype (column percentage), and the adjusted standardized residual (z*-*score). A Bonferroni-corrected significance threshold for the adjusted standardized residual was |z| ≥ 2.77, α_adjusted_ = 0.0056. Z-values greater than 2.77 indicate that significantly more individuals were observed in a given cell than expected by chance (these cells are displayed in bold), whereas z-values less than −2.77 indicate that significantly fewer individuals were observed than expected by chance.

|  | **Command** | **Modifier** | **Syntactic** |
|---|---|---|---|
| **Very true** | N = 670 (11.2%)<br>z = –32.85 | N = 2301 (23.6%)<br>z = –10.14 | **N = 2236 (60.8%)<br>z = 51.65** |
| **Somewhat true** | N = 1285 (21.5%)<br>z = –16.11 | **N = 3556 (36.5%)<br>z = 22** | N = 853 (23.2%)<br>z = –9.09 |
| **Not true** | **N = 4031 (67.3%)<br>z = 44.12** | N = 3882 (39.9%)<br>z = –11.14 | N = 587 (16%)<br>z = –37.79 |

Conversely, the Modifier Phenotype showed an intermediate propensity for stacking blocks, and reduced propensity for constructing both simple and complex meaningful structures. It showed modest nonsignificant overrepresentation in the “Very true” category for (1) stacking two blocks (z = 1.97; Table 16) and (2) stacking three blocks (z = 2.73; Table 17), while showing significant underrepresentation for (3) constructing simple structures (z = −3.06; Table 18) and (4) constructing complex structures (z = −10.14; Table 19).

Finally, the Syntactic Phenotype showed a strong propensity for construction. It showed significant overrepresentation in the “Very true” category across all four items: (1) stacking two blocks (z = 31.61; Table 16), (2) stacking three blocks (z = 31.50; Table 17), (3) constructing simple structures (z = 47.04; Table 18), and (4) constructing complex structures (z = 51.65; Table 19).

### Imitation

Imitative behavior was assessed using the parent-report item: *[My child] Does not imitate.* Response options were “Very true,” “Somewhat true,” and “Not true.” To ensure consistency of presentation, this reverse-scored item was inverted and is reported throughout this paper as *[My child] imitates*.

Responses were recorded accordingly, with the original “Not true,” “Somewhat true,” and “Very true” becoming “Very true,” “Somewhat true,” and “Not true,” respectively.

A Pearson’s chi-square test of independence was performed to examine the association between imitative behavior and comprehension phenotypes (Table 20). The association was highly significant (χ²(4, N = 62,414) = 2703.46, p < 0.0001), indicating that imitative behavior differed substantially across comprehension phenotypes. To identify the specific phenotype–imitative behavior combinations contributing to this association, adjusted standardized residuals (*z-*scores) were calculated for each cell and evaluated using a Bonferroni-corrected significance threshold (|z| ≥ 2.77, α_adjusted_ = 0.0056).

**Table 20.** Summary of associations between comprehension phenotypes and imitative behavior assessed using the parent-report item: *[My child] Does not imitate.* Response options were “Very true,” “Somewhat true,” and “Not true.” To ensure consistency of presentation, this reverse-scored item was inverted and is reported throughout this paper as *[My child] imitates*. Responses were recorded accordingly, with the original “Not true,” “Somewhat true,” and “Very true” becoming “Very true,” “Somewhat true,” and “Not true,” respectively. Each cell shows the number of participants, the percentage of participants within the corresponding comprehension phenotype (column percentage), and the adjusted standardized residual (z*-*score). A Bonferroni-corrected significance threshold for the adjusted standardized residual was |z| ≥ 2.77, α_adjusted_ = 0.0056. Z-values greater than 2.77 indicate that significantly more individuals were observed in a given cell than expected by chance (these cells are displayed in bold), whereas z-values less than −2.77 indicate that significantly fewer individuals were observed than expected by chance.

|  | **Command** | **Modifier** | **Syntactic** |
|---|---|---|---|
| **Very true** | N = 7903 (35.6%)<br>z = –44.75 | **N = 14999 (51.1%)<br>z = 16.53** | **N = 6827 (62.7%)<br>z = 34.72** |
| **Somewhat true** | **N = 10280 (46.3%)<br>z = 29.65** | N = 11151 (38%)<br>z = –2.43 | N = 2614 (24%)<br>z = –34.21 |
| **Not true** | **N = 4021 (18.1%)<br>z = 22.93** | N = 3178 (10.8%)<br>z = –20.48 | N = 1441 (13.2%)<br>z = –2 |

The Command Phenotype showed reduced imitative behavior, with significant underrepresentation in the “Very true” category (z = −44.75). In contrast, the Modifier and Syntactic Phenotypes showed strong imitative behavior, with significant overrepresentation in the “Very true” category for both the Modifier Phenotype (z = 16.53) and the Syntactic Phenotype (z = 34.72).

### Pretend play

A propensity for pretend play was assessed using the parent-report item: *[My child] engages in a VARIETY of make-believe activities (such as: playing house, playing with toy soldiers, building forts and castles, etc.).* Response options were “Very true,” “Somewhat true,” and “Not true.”

A Pearson’s chi-square test of independence was performed to examine the association between pretend play and comprehension phenotypes (Table 21). The association was highly significant (χ²(4, N = 62,414) = 18689.38, p < 0.0001), indicating that pretend play differed substantially across comprehension phenotypes. To identify the specific phenotype–pretend play combinations contributing to this association, adjusted standardized residuals (*z-*scores) were calculated for each cell and evaluated using a Bonferroni-corrected significance threshold (|z| ≥ 2.77, α_adjusted_ = 0.0056).

**Table 21.** Summary of associations between comprehension phenotypes and pretend play. A propensity for pretend play was assessed using the parent-report item: *[My child] engages in a VARIETY of make-believe activities (such as: playing house, playing with toy soldiers, building forts and castles, etc.).* Response options were “Very true,” “Somewhat true,” and “Not true.” Each cell shows the number of participants, the percentage of participants within the corresponding comprehension phenotype (column percentage), and the adjusted standardized residual (z*-*score). A Bonferroni-corrected significance threshold for the adjusted standardized residual was |z| ≥ 2.77, α_adjusted_ = 0.0056. Z-values greater than 2.77 indicate that significantly more individuals were observed in a given cell than expected by chance (these cells are displayed in bold), whereas z-values less than −2.77 indicate that significantly fewer individuals were observed than expected by chance.

|  | **Command** | **Modifier** | **Syntactic** |
|---|---|---|---|
| **Very true** | N = 743 (3.3%)<br>z = –69.18 | N = 4673 (15.9%)<br>z = –9.75 | **N = 5512 (50.7%)**<br>**z = 100.12** |
| **Somewhat true** | N = 4520 (20.4%)<br>z = –56.65 | **N = 13447 (45.9%)**<br>**z = 54.03** | N = 3816 (35.1%)<br>z = 0.4 |
| **Not true** | **N = 16941 (76.3%)**<br>**z = 106.71** | N = 11208 (38.2%)<br>z = –44.15 | N = 1554 (14.3%)<br>z = –76.57 |

The Command and Modifier Phenotypes showed reduced propensity for pretend play, with significant underrepresentation in the “Very true” category for both the Command Phenotype (z = −69.18) and the Modifier Phenotype (z = −9.75). In contrast, the Syntactic Phenotype showed a strong propensity for pretend play, with significant overrepresentation in the “Very true” category (z = 100.12).

### Sensitivity analysis in participants aged 10 years and older

Of the 62,414 participants, 6,650 were aged 10 years or older (10-plus subgroup): 2,776 (41.7%) with the Command Phenotype, 2,963 (44.6%) with the Modifier Phenotype, and 911 (13.7%) with the Syntactic Phenotype (Supplementary Table 7). Compared with the full cohort, the 10-plus subgroup contained a lower proportion of individuals with the Syntactic Phenotype (13.7% vs. 17.4%) and a higher proportion with the Command Phenotype (41.7% vs. 35.6%). This shift likely reflects selective attrition: caregivers of children who acquire syntactic comprehension may be less likely to continue using a language therapy app, whereas those of more severely affected children may continue to use it into adolescence.

Consistent with this interpretation, mean age was highest among participants with severe ASD (Table 3 and Supplementary Table 7).

With the exception of construction ability, which was not analyzed in this subgroup, all associations between comprehension phenotypes and abilities remained highly significant (all p < 0.0001; Supplementary Tables 8 to 20). As expected given the smaller sample size, adjusted standardized residuals were smaller than in the full cohort, however, no significant residual changed direction relative to the full cohort.

## Discussion

This study is motivated by the observation that many individuals with neurodevelopmental disorders do not acquire full syntactic comprehension. Instead, their language comprehension remains at one of two discrete developmental stages: the Command Phenotype or the Modifier Phenotype. Whereas the Command Phenotype can be trained in nonhuman primates, the Modifier Phenotype has never been demonstrated in any nonhuman species. This makes the Modifier Phenotype particularly intriguing as a candidate intermediate stage in the evolution of human language and cognition, as proposed by several evolutionary theories ^75–80^.

Previous studies have demonstrated the robustness of the Modifier Phenotype. Children consistently plateau at this developmental stage across a wide range of groups, including gender ^6^, age groups (4 to 6 years, 6 to 12 years, 12 to 22 years) ^4,6^, spoken-languages (English, Spanish, Portuguese, Italian, Russian, Chinese, French, German, or Korean) ^5^, verbal ability ^6^, level of parental education ^6^, and diagnostic categories (e.g., ASD, mild language delay, apraxia, specific language impairment, sensory processing disorder, social communication disorder, Down syndrome, and ADHD) ^5,6^.

The present study extends our previously published analysis of language phenotypes in a cohort of 62,414 individuals with autism spectrum disorder (ASD) aged 4–22 years ^8^. Here, we further characterize this same cohort by exploring the broader cognitive profile associated with the Modifier Phenotype. We describe the behavioral and cognitive characteristics of individuals who have plateaued at this developmental stage and compare them with individuals who remained at the Command Phenotype or progressed to the Syntactic Phenotype (Table 22):

**Table 22.** Summary of abilities associated with the Command, Modifier, and Syntactic Comprehension Phenotypes. Mean nonverbal IQ values are from prior studies ^8,81^. Expressive language phenotypes indicate the categories significantly overrepresented in each comprehension phenotype (Table 5). Common: the "Very true" category was significantly overrepresented. Intermediate: the "Very true" category did not differ significantly from expected frequencies. Reduced: the "Very true" category was significantly underrepresented (adjusted standardized residuals, Bonferroni-corrected; Tables 6–21). Labels describe each phenotype relative to the full cohort.

|  | **Command Phenotype** | **Modifier Phenotype** | **Syntactic Phenotype** |
|---|---|---|---|
| **Mean nonverbal IQ** | ~50 | ~70 | ~90 |
| **Expressive Language Phenotype** | Predominantly nonspeaking | Single-word, less commonly Single-sentence | Multi-sentence, less commonly Single-sentence |
| **Propensity for drawing** | Reduced | Non-figurative | Figurative (drawings of recognizable people and objects) |
| **Understanding of numbers and arithmetic** | Reduced | Numbers and small-number addition | Generalized arithmetic ability |
| **Construction ability** | Reduced | Intermediate propensity for stacking 2 or 3 blocks or Lego pieces | Meaningful structures, such as a house with people inside, a castle, a fort |
| **Imitative behavior** | Reduced | Common | Common |
| **Propensity for pretend play** | Reduced | Reduced | Common |

Individuals with the Modifier Phenotype have a mean nonverbal IQ of approximately 70 ^8,81^; are typically verbal, exhibiting the Single-word or Single-sentence expressive language phenotype (Table 5); show a propensity for non-figurative drawing but a reduced propensity for figurative drawings (Tables 6-8); understand numbers and small-number addition, but do not extend this ability to generalized arithmetic (Tables 9-15); show an intermediate propensity for stacking blocks but a reduced propensity for constructing even simple meaningful structures (Tables 16-19); show imitative behavior (Table 20); and show a reduced propensity for pretend play (Table 21).

In contrast, individuals with the Command Phenotype have a mean nonverbal IQ of approximately 50 ^8,81^; are typically nonspeaking; exhibit reduced interest in drawing or art; show reduced understanding of numbers; show a reduced propensity for construction, even for stacking two blocks; display reduced imitative behavior; and demonstrate a reduced propensity for pretend play.

At the other end of the spectrum, individuals with the Syntactic Phenotype have a mean nonverbal IQ of approximately 90 ^8,81^; typically exhibit the Multi-sentence, and less commonly the Single-sentence, expressive language phenotype; produce figurative drawings; demonstrate generalized arithmetic ability; construct complex structures from blocks or Lego pieces (e.g., a house with people inside, a castle, a fort); display imitative behavior; and exhibit a strong propensity for pretend play.

Importantly, these cognitive profiles do not appear to reflect individuals who were still transitioning between phenotypes. Children with neurodevelopmental conditions younger than 10 years of age may not yet have reached their final comprehension phenotype ^7^, and the mean age of our cohort was 6.7 years. However, when the analysis was restricted to participants aged 10 years and older, all significant associations observed in the full cohort were preserved, and the profiles of expressive language, drawing, numbers and arithmetic, imitative behavior, and pretend play summarized in Table 22 were unchanged. Thus, the Modifier Phenotype profile, including a propensity for non-figurative drawing, understanding of numbers and small-number addition, and imitative behavior, together with a reduced propensity for figurative drawing, generalized arithmetic, and pretend play, persists into adolescence and young adulthood. This persistence supports the interpretation of the Modifier Phenotype as a stable developmental endpoint rather than a transitional stage. Construction abilities could not be evaluated in this older subgroup and remain to be confirmed.

The three prototypical cognitive profiles may appear to be contradicted by autistic savants, who are often described as nonspeaking individuals with exceptional abilities in rapid arithmetic calculation or figurative drawing ^82,83^. However, expressive language does not reliably predict the level of language comprehension ^67,84,85^. For example, in our cohort, 4.8% of individuals with the Syntactic Phenotype (527 of 10,882) were nonspeaking (Table 5). Thus, some autistic savants may be nonspeaking despite possessing the Syntactic Phenotype. In such individuals, advanced arithmetic abilities or figurative drawing skills would be consistent with the cognitive profile associated with the Syntactic Phenotype.

Furthermore, some autistic savants with the Command or Modifier Phenotype may possess exceptional memory for numerical information, enabling them to produce correct answers to certain calculations without engaging in the combinatorial mental operations typically required for arithmetic reasoning ^83^. Similarly, a limited repertoire of figurative drawing can be routinized through procedural learning in the basal ganglia, analogous to learning a handwritten signature. Once proceduralized, these drawings no longer require the combinatorial mental pre-planning characteristic of typical figurative drawing.

The association of the Modifier Phenotype with small-number addition, but not with other arithmetic operations, warrants comment. Small-number addition (e.g., 2 + 3) may be acquired through memorized number facts or routinized counting procedures and therefore does not by itself indicate the combinatorial operations required for generalized arithmetic. Consistent with this interpretation, the Modifier Phenotype was significantly overrepresented among individuals reported to add small numbers (z = 4.97; Table 10), but not among those reported to add larger numbers (z = −1.11; Table 11), and was significantly underrepresented among those reported to perform subtraction of small numbers (z = −4.02; Table 12), even though problems such as 3 − 2 involve numerical quantities no larger than those in 2 + 3. If individuals with the Modifier Phenotype were performing genuine mental operations on numerical quantities, one would expect comparable performance on addition and subtraction of equally small numbers. The observed dissociation instead suggests that small-number addition, which is typically practiced earlier and more frequently than subtraction ^9^, may be retrieved from memory as a fixed association between a problem and its answer, analogous to the routinized responses described above for autistic savants. Generalized arithmetic, by contrast, requires the LPFC to manipulate and recombine mental representations of quantities encoded in the posterior cortex, a capacity that, in our model, depends on more extensive fronto-posterior connectivity associated with the Syntactic Phenotype.

Importantly, the communication abilities of individuals with the Modifier Phenotype should not be trivialized. Despite limitations in syntactic comprehension, many individuals engage in lengthy conversations with parents, teachers, or caregivers, both in person and over the phone. They can describe daily experiences, express preferences and emotions, recount activities in which they participated, and communicate about many other personally relevant topics. Their speech may be well-articulated and include grammatically appropriate sentences.

The uniformity of the three comprehension phenotypes across a wide range of native languages, countries, parental education levels, and diagnostic categories ^4–6^ indicates that they represent culture-independent neurological attractor states ^86,87^. The persistence of the associated cognitive profiles in participants aged 10 years and older further supports this interpretation. When the Syntactic Phenotype cannot be attained, development appears to converge on the Modifier Phenotype; when the Modifier Phenotype cannot be attained, development converges on the Command Phenotype. Intermediate stable states are not observed, suggesting that progression between the three comprehension phenotypes is all-or-none ^4–8^.

### Evolutionary dating of comprehension phenotypes based on cognitive profiles

If human cognitive evolution progressed through a similar tri-stage developmental trajectory, the phenotypic boundaries identified in the present study offer a novel framework for explaining the punctuated plateaus of technological and artistic innovation observed in the archaeological record: the transitions from the Command to the Modifier Phenotype and from the Modifier to the Syntactic Phenotype may have constituted major cognitive gateways.

(1) The strong association of figurative drawing, arithmetic abilities, and construction of complex structures within the Syntactic Phenotype cohort suggests that syntactic comprehension and spatio-relational combinatorial thinking may rely on a shared cognitive architecture. If so, the appearance of figurative art ^88,89^, the rapid diversification of composite tool technologies ^90,91^, the construction of sophisticated dwellings ^92^, and counterfactual religious thinking reflected in adorned burials ^93,94^ during the Upper Paleolithic Revolution may mark the evolutionary emergence of the Syntactic Phenotype in hominins. The strong genetic evidence for an out-of-Africa expansion of a small ancestral human population approximately 70,000 years ago suggests that this newly emerging phenotype may have spread with these populations, potentially contributing to the global emergence of the Upper Paleolithic cultural complex ^95–104^. Furthermore, the clustering of the Multi-sentence expressive Phenotype with the Syntactic Phenotype suggests that modern communication may have likewise emerged during the same period.

(2) Similarly, the association of non-figurative drawing, the ability to stack blocks, imitative behavior, and understanding of numbers within the Modifier Phenotype cohort suggests that these capacities may share a common cognitive architecture. If so, the earliest non-figurative artifacts may mark the evolutionary emergence of the Modifier Phenotype. Notably, chimpanzees have not been able to learn to copy parallel line patterns (Tetsuro Matsuzawa, personal communication), whereas the earliest known geometric engraving—a zigzag pattern of parallel lines incised on a freshwater shell from Trinil, Java— has been dated to approximately 540,000 years ago ^105^. Likewise, chimpanzees fail to imitate novel actions ^106^ and do not manufacture composite tools, whereas hominins used composite hafting technology as early as 500,000 years ago ^107,108^. Taken together, these observations provide direct archaeological evidence that Modifier-level cognition was present by at least 540,000 years ago. Indirect evidence from Acheulean tool manufacture and the control of fire, discussed below, suggests that it may have emerged as early as 1.8 million years ago. Non-figurative artifacts became considerably more abundant during the Middle Paleolithic and Middle Stone Age, including cross-hatched engravings ^109^, engraved ochres ^110^, perforated shells ^111–115^, and the use of pigments ^111^. Because these artifacts postdate the proposed emergence of Modifier-level cognition by several hundred thousand years, they are more likely to reflect its elaboration and cultural transmission than its origin.

Furthermore, the association of the Single-word and Single-sentence expressive phenotypes with the Modifier Phenotype is consistent with anatomical evidence that adaptations for speech emerged during the late Lower Paleolithic. The hyoid bone was ape-like in Australopithecus afarensis approximately 3.3 million years ago ^116^ but modern-like in hominins from Sima de los Huesos approximately 430,000 years ago ^117^ and in Neanderthals ^118,119^. Similarly, reconstructions of the outer and middle ear indicate that the Sima de los Huesos hominins and Neanderthals possessed auditory capacities tuned to the frequency range of human speech ^120–122^, and comparative analyses of the vocal tract suggest that Neanderthals and *Homo sapiens* shared the anatomical capacity for articulate speech ^54,123,124^. Because these features are shared by Neanderthals and *Homo sapiens*, they were likely already present in their common ancestor. Complementary molecular evidence comes from FOXP2, a highly conserved transcription factor. Mutations in FOXP2 cause a specific language disorder characterized by impaired orofacial coordination, speech production, grammar, and language comprehension ^125^. Following the divergence from chimpanzees, the hominin FOXP2 protein acquired two amino acid substitutions that predate the split between *Homo sapiens* and Neanderthals ^126–128^. This genetic timeline indicates that natural selection favoring more articulate speech occurred prior to the *Homo sapiens*–Neanderthal divergence approximately 600,000 years ago ^129^. Taken together, the anatomical and molecular evidence suggests that Modifier Phenotype-like speech and comprehension capacities emerged before 600,000 years ago.

(3) Finally, the association of the Command Phenotype with the absence of speech, nonfigurative drawing, numerical understanding, construction abilities, imitation, and pretend play is consistent with a cognitive stage predating the emergence of nonfigurative drawings, composite tools, and anatomical adaptations for articulate speech.

### A neuroevolutionary model of the Modifier Phenotype

The neurobiological mechanisms underlying each comprehension phenotype were described in our previous work ^6^. Central to this model is the finding that the Syntactic Phenotype depends on intact fronto-temporal and fronto-parietal white matter tracts (the arcuate fasciculus and the superior longitudinal fasciculus), which enable the executive center in the lateral prefrontal cortex (LPFC) to exert top-down control over the posterior cortex required for syntactic comprehension ^29–33^ (Figure 1).

Consistent with this framework, individuals with neurodevelopmental disorders expressing the Command and Modifier Phenotypes typically exhibit reduced myelination and tract volume in these specific pathways ^30,39,40^. Furthermore, acute damage to these networks in neurotypical adults (e.g., following a stroke) can result in regression from the Syntactic Phenotype to the Modifier Phenotype 130,131.

In nonhuman primates, these pathways are significantly shorter and primarily connect the homologues of Broca’s and Wernicke’s areas, leaving much of the posterior cortex, including the temporal and parietal cortex, beyond the direct top-down influence of the LPFC ^34^ (Figure 1). This neuroanatomical constraint likely explains the inability of nonhuman primates to acquire the Syntactic or even the Modifier Phenotype. Following the divergence of the human and chimpanzee lineages six million years ago, these white matter tracts underwent substantial elongation and volumetric expansion in the human lineage. In modern humans, they connect the LPFC with widespread posterior cortical regions via more than 100 million heavily myelinated axons ^35–38^. Consequently, humans can exert far greater executive control over posterior cortical regions, enabling abstract reasoning, multi-step problem-solving, and the construction of complex imaginative scenarios, including the representation of spatial relationships and the processing of elaborate narratives. Individuals with the Modifier Phenotype can follow an instruction to find “*the small green straw*” (from a set of straws, Lego pieces, and pencils of different sizes and colors) by first imagining the *small green straw* and then matching the mental image to the item in the set, because their LPFC can control mental representations (encoded in the posterior cortex) via fronto-posterior connections ^6^. Individuals with the Syntactic Phenotype can follow an instruction to put “*the monkey under the lion*” (using toy manipulatives) by first imagining *the monkey under the lion* and then enacting their mental image with manipulatives, because their LPFC has even greater control over mental representations (encoded in the posterior cortex) via fronto-posterior connections.

Viewed through the lens of brain connectivity evolution, our hominin ancestors likely transitioned through a state of partial fronto-posterior connectivity analogous to that observed today in individuals with neurodevelopmental disorders expressing the Modifier Phenotype. Consequently, the Modifier Phenotype may provide a model for understanding their cognitive profile.

### Future research

Although the motion of any individual air molecule is effectively unpredictable, the collective dynamics of billions of molecules reveal emergent attractors that allow us to model the weather. Likewise, although every individual with the Modifier Phenotype has a unique set of abilities, large cohorts reveal population-level patterns shaped by shared genetic influences. Our ancestors were shaped by the same genes whose mutations, in some modern children, contribute to the persistence of the Modifier Phenotype ^132–134^. Therefore, this natural laboratory may provide a window into the prototypical cognitive profiles of long-extinct human ancestors, helping to answer fundamental questions about the evolution of language and cognition.

(1) Future research should explore additional linguistic abilities associated with the Modifier Phenotype. Does the fronto-posterior neurocognitive architecture underlying the Modifier Phenotype support comprehension of noun–verb combinations (e.g., distinguishing “boy runs” from “girl runs” or “boy walks”); of morphemically-altered-verb-noun combinations (e.g., distinguishing “running boy” from “running girl” or “walking boy”); negation (e.g., distinguishing “red cat” from “cat [that is] not red”); and other combinatorial linguistic forms? To date, our analyses have relied primarily on parent-reports; however, it is challenging to convey to caregivers the precise linguistic distinctions we aim to assess. Direct evaluation of individuals with the Modifier Phenotype is therefore necessary. Such assessments would also address concerns regarding the validity of parent-reported language abilities by enabling independent clustering analyses based on clinician-assessed skills.

(2) Investigating shared genetic drivers of receptive and expressive language levels may help clarify their relative evolutionary timing. In modern children with ASD, comprehension and expressive language appear to follow a developmental pattern of asynchronous advancement. Initially, comprehension appears to precede expression: most individuals with the Command Phenotype understand single words but cannot produce them (54.6% of those exhibiting the Command Phenotype), and most individuals with the Modifier Phenotype understand noun–adjective combinations despite remaining nonspeaking or producing only single-word utterances (58.6% of those exhibiting the Modifier Phenotype). If this developmental sequence provides a model for possible evolutionary transitions, it suggests that during the Lower Paleolithic, the development of fronto-posterior connectivity may have enabled increasingly sophisticated cognition characteristic of the Modifier Phenotype, preceding the emergence of the neural and anatomical adaptations required for articulate speech. In turn, Modifier-level cognition may have driven gradual improvements in vocal anatomy and speech motor control (cognition-first theory of language acquisition).

(3) The earliest intentionally modified stones appear in the archaeological record around 3.3 million years ago ^135^. However, evidence suggests that this early manufacturing process was primarily optimized for producing sharp flint flakes knapped from a core ^136,137^. Although hominins also utilized the remaining core, known as the Mode 1 Oldowan chopper, it was likely not the primary goal of the manufacturing process. The technological transition to symmetrical Mode 2 Acheulean handaxes with extended cutting edges occurred around 1.8 million years ago ^138^. Mode 2 tools were substantially more efficient than Mode 1 choppers but were also considerably more difficult to manufacture, likely requiring a mental template to guide the intended final form. Ian Tattersall writes: “To make a carefully shaped hand ax from a lump of rock not only demanded a sophisticated appreciation of how stone can be fashioned by fracture, but a mental template in the mind of the toolmaker that determined the eventual form of the tool” ^139^. Importantly, recalling the appearance of a handaxe from memory would not have been sufficient; the template would need to be mentally resized to accommodate the unique characteristics of each cobble. The mental template is encoded in the posterior cortex, while the act of resizing is controlled by the LPFC through fronto-temporal pathways—the same neurocognitive mechanism that supports comprehension of modified noun phrases such as “*Give me the small (big) pencil*.” Accordingly, the neurocognitive mechanisms underlying Modifier-level cognition may have emerged as early as 1.8 million years ago, enabling the development of Mode 2 Acheulean technology ^138^, although this inference is indirect and predates the earliest known geometric engraving by more than a million years.

(4) Control of fire may have been another innovation associated with the emergence of Modifier-level cognition. The neural architecture underlying the Command Phenotype lacks the executive capacity required to modify mental representations and therefore would likely be insufficient to anticipate the changing behavior of fire or to maintain it over extended periods. By contrast, the Modifier-level executive abilities may have supported these behaviors. Maintaining a fire requires an individual to have a dynamic mental template of a flame, anticipate its future need for fuel, and feed it with the appropriate grade of fuel (tinder, kindling, and larger pieces of wood). Such behaviors depend on the enhanced fronto-posterior connectivity proposed to underlie the Modifier Phenotype, allowing hominins to treat fire not merely as a physical object but as a dynamic process whose changing size, intensity, and behavior require continuous predictive maintenance. In turn, the substantial caloric gains made possible by cooking may have supported the metabolic demands of an expanding brain size, creating a positive feedback loop between neurobiology and cultural innovation. The chronology of controlled fire is broadly consistent with this hypothesis. Although the earliest widely accepted evidence for controlled fire dates to approximately 800,000 years ago ^140,141^, more recent studies have proposed that hominins may have controlled fire as early as 1.8 million years ago ^142^.

(5) Without advanced spatio-relational mental simulation abilities associated with the Syntactic Phenotype, hominins of the Lower and Middle Paleolithic would have been unable to invent animal traps, plan sophisticated dwellings, or design tailored clothing patterns. To cut and sew an animal hide into a well-fitting garment, one must first mentally simulate the process, including how separate components can be combined into a finished product that conforms to the body. This process requires maintaining a hierarchical representation of a future object and applying spatio-relational transformations to its component parts before they exist in their final configuration. Such mental simulation of garment components would have required cognitive abilities associated with the Syntactic Phenotype. Accordingly, the proposed model predicts that archaeological evidence of technologies requiring such complex spatio-relational planning, such as eyed bone needles used for stitching clothing, should be absent prior to the Upper Paleolithic Revolution. In fact, the earliest eyed bone needles have been dated to 61,000 years ago ^143^, which is consistent with the hypothesized timeline for the Syntactic Phenotype. Future research could, where possible, examine whether these and other predicted behavioral limitations are observed in modern individuals with the Modifier Phenotype.

(6) The Modifier Phenotype typically represents the highest level of comprehension attainable in genetically-typical individuals who lacked exposure to syntactically rich conversations during early childhood, even after extensive postpubertal language therapy ^144–152^. Such cases are extremely rare and are unlikely to have substantially influenced our cohort. However, they demonstrate that the Modifier Phenotype is not exclusively determined by genetic factors and may also arise from cultural deprivation. Accordingly, the Modifier Phenotype provides a potential framework for investigating gene–culture interactions in the evolution of language.

(7) Genetic studies have shown that several genes associated with ASD also played important roles in the evolution of human language, including *FOXP2* ^134,153,154^, *POU3F2* ^155^, *SRGAP2A* ^156^, and *CNTNAP2* ^157^. It may therefore be informative to establish a large database of genetic variants associated with the Modifier Phenotype and cross-reference these variants with genes that underwent evolutionary change during the Middle to Late Paleolithic. Such a resource could reveal shared genetic mechanisms that may have contributed to the evolutionary transition from the Modifier to the Syntactic Phenotype in early hominins and may also contribute to persistence of the Modifier Phenotype in individuals with neurodevelopmental disorders today. Identifying these mechanisms could provide insights into the biological basis of language acquisition and help prioritize candidate molecular pathways for future pharmacological or genetic interventions aimed at facilitating progression to the Syntactic Phenotype.

(8) As noted above, comprehension precedes language expression in individuals with neurodevelopmental disorders. If this developmental sequence provides a model for evolutionary transitions, it suggests that during the Lower Paleolithic, the executive cognition characteristic of the Modifier Phenotype may have been acquired before articulate speech had emerged. In this case, a gestural system of communication may have assisted hominins, as suggested by several researchers ^158–167^. Such a system could have supported communication of Modifier-level concepts, for example, conveying requests such as “give me a bigger stone” through combinations of gestures representing an object, a property, and an action. Taken together, these observations permit speculation about the developmental sequence of receptive and expressive abilities. First, hominins may have acquired the Command Phenotype by the early Lower Paleolithic (∼3 million years ago), using simple gestures to communicate objects and actions (e.g., “[give me | take away | throw | break] that [stone | stick]”).

Second, by approximately 1.8 million years ago, hominins may have acquired the Modifier Phenotype and expanded their gestural communication to include concepts such as “bigger | smaller,” “more | fewer,” and other adjectival properties. Third, gestural communication may have been complemented by the Single-word expressive Phenotype. Fourth, by approximately 600,000 years ago, gestural communication may have been supplanted by the Single-sentence expressive Phenotype, enabled by a modern or near-modern vocal apparatus. Fifth, the acquisition of the Syntactic Phenotype 70,000 years ago may have caused the cognitive and communicative changes associated with the Upper Paleolithic revolution ^95^.

### Limitations

Parent reports may overestimate or underestimate a child’s abilities in individual cases ^168^. However, parents have extensive familiarity with their children’s day-to-day comprehension abilities, providing insights, such as the ability to understand complex explanations and fairy tales, that are difficult to capture in a clinical office setting. By aggregating and clustering language abilities across tens of thousands of individuals, we can identify robust population-level patterns that are less susceptible to individual reporting variability. Furthermore, multiple studies suggest that parent reports of language skills do not significantly differ from direct clinicians’ assessments ^9,169–171^ and studies of our database indicate a high prevalence of consistent and truthful parent reporting ^67,70,73^.

Another limitation of this study is participant selection bias. All participants had been diagnosed with ASD, a condition defined by deficits in social communication and the presence of restricted, repetitive behaviors ^72^. Consequently, the study cohort is inherently biased with respect to social functioning. If we were to analyze social measures, we would expect uniformly reduced performance across participants. Accordingly, this study does not examine social items. Instead, we focus on a set of orthogonal abilities that are not part of the ASD diagnostic criteria, including language comprehension, expressive language, propensity for drawing, understanding of numbers and arithmetic, constructional ability, imitative behavior, and pretend play. Despite impaired social development, these domains encompass the full spectrum of cognitive development, with the Syntactic Phenotype representing individuals with typically developed syntactic comprehension. At the genetic level, this approach leverages the phenomenon of pleiotropy, whereby individual genes influence multiple, seemingly unrelated traits. On an evolutionary level, this approach allows us to examine how genetically driven departures from the socially optimized developmental trajectory extend beyond the social domain to influence cognitive functions.

Another limitation concerns the item Understands NUMBERS, which was used both to define the comprehension phenotypes and as an outcome variable. Because cluster assignment depended in part on responses to this item, its association with comprehension phenotype cannot be interpreted as independent evidence. However, the six arithmetic items, which were not included in the cluster analysis, showed the same ordering across phenotypes: the Command Phenotype was underrepresented, and the Syntactic Phenotype overrepresented, in the "Very true" category for all six items, while the Modifier Phenotype was overrepresented for small-number addition (Table 10). Thus, the association between comprehension phenotype and numerical ability does not rest solely on the item used in clustering.

### Conclusions

As the number of deleterious genetic variants crosses a critical threshold, brain development becomes derailed from the typical trajectory optimized by millions of years of evolution for social cognition and language. This natural laboratory of spontaneous genetic variation provides an opportunity to examine the effects of genetic de-optimization on the final destinations of brain development. In previous studies, we demonstrated that these developmental outcomes are discontinuous along the axis of syntactic comprehension, with only three phenotypes and no intermediate phenotypes identified ^4–8^. The present study extends the characterization of these three comprehension phenotypes to a broader set of associated cognitive abilities (Table 22) and demonstrates that these abilities also differ markedly across the three phenotypes. Taken together, these findings suggest that the neurocognitive landscape is constrained to three attractor states, each characterized by a distinct set of behaviors. If this constraint reflects a fundamental property of human neurocognitive organization, similar stages of brain organization and their resulting behaviors may have characterized the evolutionary emergence of modern human cognition.

## Funding

This research received no external funding.

## Acknowledgements

We wish to thank all participants’ caregivers who found time to complete children’s assessments. The language therapy app used to collect the data presented in this manuscript was made possible by the contributions of Rita Dunn, Alexander Faisman, Jonah Elgart, Lisa Lokshina, and Yulia Dumov.

## Competing Interests

Authors declare no competing interests.

## Notes

https://doi.org/10.17605/OSF.IO/3MFYC

### Competing Interest Statement

The authors have declared no competing interest.

### Summary of Updates

Additional analysis: Sensitivity analysis in participants aged 10 years and older Children with neurodevelopmental conditions younger than 10 years of age may still be transitioning between comprehension phenotypes 7. Because the mean age of the cohort was 6.7 years, some participants classified as having the Command or Modifier Phenotype may not yet have reached their final language comprehension phenotype. To ensure that the cognitive profiles associated with each phenotype were not driven by individuals in transition, we repeated all analyses in the subgroup of participants aged 10 years and older (N = 6,650; Supplementary Table 6). Comprehension phenotype assignments were retained from the clustering analysis of the full cohort, so that each phenotype was defined identically in both analyses. For each ability, a Pearson's chi-square test of independence was performed, and adjusted standardized residuals were evaluated using the same Bonferroni-corrected thresholds as in the main analysis.

