## Supplemental material for "Three Levels of Language Comprehension in Neurodevelopmental Disorders: Implications for the Evolution of Human Cognition"

### Supplementary Material

Supplementary Table 1: Autism Treatment Evaluation Checklist (ATEC) [1], subscale 1: Speech/Language/Communication. The answers choices were: not true, somewhat true, very true.

| |
| --- |
| **1. Knows own name** |
| **2. Responds to ‘No’ or ‘Stop’** |
| **3. Can follow some commands** |
| 4. Can use one word at a time (No!, Eat, Water, etc.) |
| 5. Can use 2 words at a time (Don't want, Go home) |
| 6. Can use 3 words at a time (Want more milk) |
| 7. Knows 10 or more words |
| 8. Can use sentences with 4 or more words |
| 9. Explains what he/she wants |
| 10. Asks meaningful questions |
| 11. Speech tends to be meaningful/relevant |
| 12. Often uses several successive sentences |
| 13. Carries on fairly good conversation |
| 14. Has normal ability to communicate for his/her age |

Supplementary Table 2: ATEC subscale 2: Sociability**.** The answers choices were: not true, somewhat true, very true.

| |
| --- |
| 1. Seems to be in a shell – you cannot reach him/her |
| 2. Ignores other people |
| 3. Pays little or no attention when addressed |
| 4. Uncooperative and resistant |
| 5. No eye contact |
| 6. Prefers to be left alone |
| 7. Shows no affection |
| 8. Fails to greet parents |
| 9. Avoids contact with others |
| 10. Does not imitate |
| 11. Dislikes being held/cuddled |
| 12. Does not share or show |
| 13. Does not wave ‘bye bye’ |
| 14. Disagreeable/not compliant |
| 15. Temper tantrums |
| 16. Lacks friends/companions |
| 17. Rarely smiles |
| 18. Insensitive to other's feelings |
| 19. Indifferent to being liked |
| 20. Indifferent if parent(s) leave |

Supplementary Table 3: ATEC subscale 3: Sensory/Cognitive awareness**.** The answers choices were: not true, somewhat true, very true.

| |
| --- |
| 1. Responds to own name |
| **2. Responds to praise** |
| 3. Looks at people and animals |
| 4. Looks at pictures (and T.V.) |
| 5. Does drawing, coloring, art |
| 6. Plays with toys appropriately |
| 7. Appropriate facial expression |
| 8. Understands stories on T.V. |
| 9. Understands explanations |
| 10. Aware of environment |
| 11. Aware of danger |
| 12. Shows imagination |
| 13. Initiates activities |
| 14. Dresses self |
| 15. Curious, interested |
| 16. Venturesome - explores |
| 17. “Tuned in” — Not spacey |
| 18. Looks where others are looking |

Supplementary Table 4: ATEC subscale 4: Health/Physical/Behavior**.** The answers choices were: not a problem, minor problem, moderate problem, and serious problem.

| |
| --- |
| 1. Bed-wetting |
| 2. Wets pants/diapers |
| 3. Soils pants/diapers |
| 4. Diarrhea |
| 5. Constipation |
| 6. Sleep problems |
| 7. Eats too much/too little |
| 8. Extremely limited diet |
| 9. Hyperactive |
| 10. Lethargic |
| 11. Hits or injures self |
| 12. Hits or injures others |
| 13. Destructive |
| 14. Sound-sensitive |
| 15. Anxious/fearful |
| 16. Unhappy/crying |
| 17. Seizures |
| 18. Obsessive speech |
| 19. Rigid routines |
| 20. Shouts or screams |
| 21. Demands sameness |
| 22. Often agitated |
| 23. Not sensitive to pain |
| 24. “Hooked” or fixated on certain objects/topics |
| 25. Repetitive movements (stimming, rocking, etc.) |

Supplementary Table 5: Mental Synthesis Evaluation Checklist (MSEC) [2]. The answers choices were: not true, somewhat true, very true.

| |
| --- |
| **1. Understands simple stories that are read aloud** |
| **2. Understands elaborate fairy tales that are read aloud (i.e. stories describing FANTASY creatures)** |
| 3. Draws a VARIETY of RECOGNIZABLE images (objects, people, animals, etc.) |
| 4. Can draw a NOVEL image following YOUR description (e.g. a three-headed horse) |
| 5. Engages in a VARIETY of make-believe activities (such as: playing house, playing with toy soldiers, building forts and castles, etc.) |
| **6. Understands some simple modifiers (i.e. green apple vs. red apple or big apple vs. small apple)** |
| **7. Understands several modifiers in a sentence (i.e. small green apple)** |
| **8. Understands size (can select the largest/smallest object out of a collection of objects)** |
| **9. Understands possessive pronouns (i.e. your apple vs. her apple)** |
| **10. Understands spatial prepositions (i.e. put the apple ON TOP of the box vs. INSIDE the box vs. BEHIND the box)** |
| **11. Understands verb tenses (i.e. I will eat an apple vs. I ate an apple)** |
| **12. Understands the change in meaning when the order of words is changed (i.e. understands the difference between 'a cat ate a mouse' vs. 'a mouse ate a cat')** |
| **13. Understands NUMBERS (i.e. two apples vs. three apples)** |
| 14. Can perform simple arithmetic: 2 + 3 = ? |
| 15. Can add larger numbers: 7 + 6 = ? |
| 16. Can perform simple subtraction: 3 – 2 = ? |
| 17. Can subtract larger numbers: 15 – 7 = ? |
| 18. Can perform simple multiplication: 2 × 2 = ? |
| 19. Can multiply larger numbers: 6 × 7 = ? |
| **20. Understands explanations about people, objects or situations beyond the immediate surroundings (e.g., “Mom is walking the dog,” “The snow has turned to water”)** |

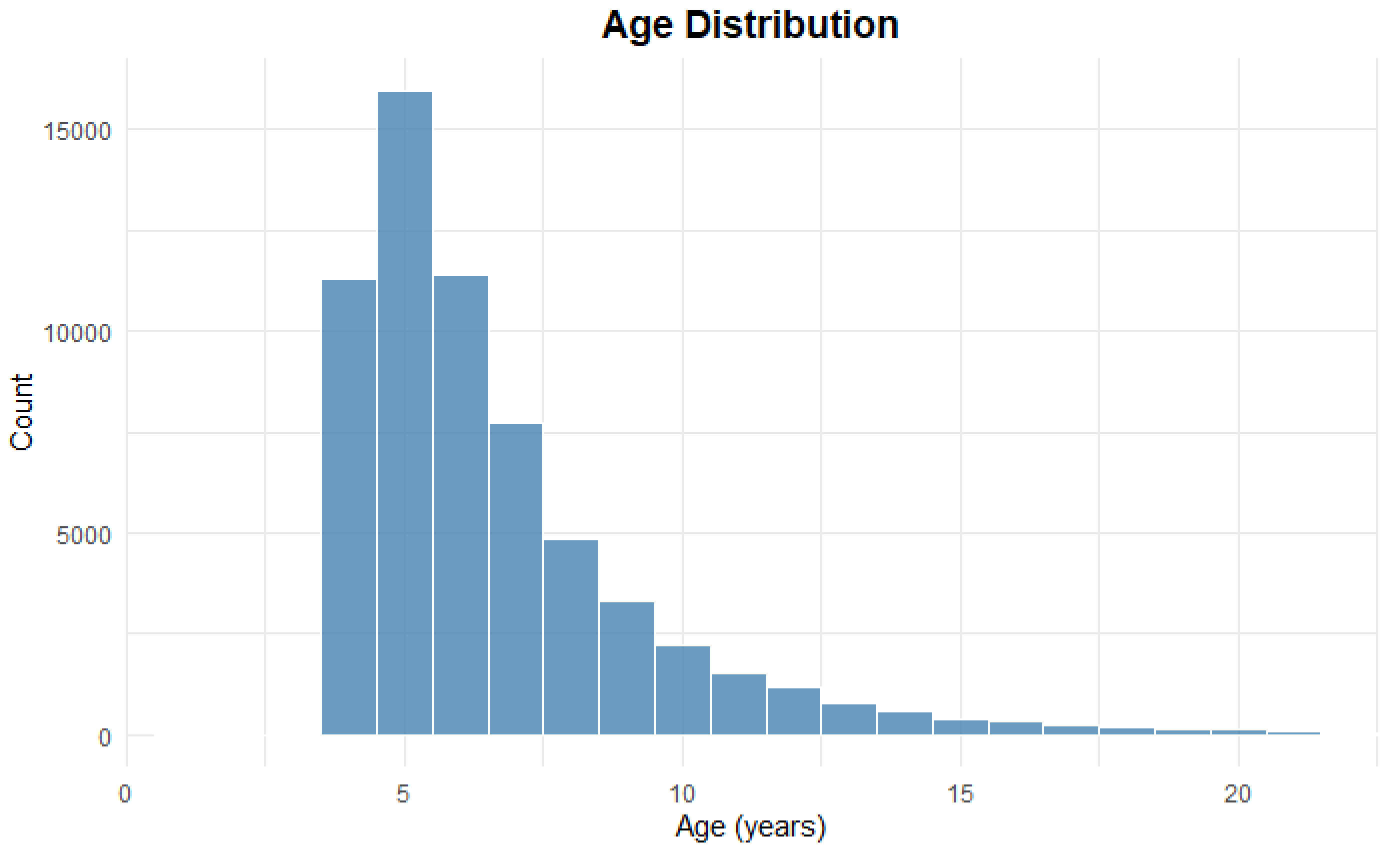


Supplementary Figure 1. Age distribution of study participants.

### Sensitivity analysis in participants aged 10 years and older

Children with neurodevelopmental conditions younger than 10 years of age may still be transitioning between comprehension phenotypes. Because the mean age of the cohort was 6.7 years, some participants classified as having the Command or Modifier Phenotype may not yet have reached their final language comprehension phenotype. To ensure that the cognitive profiles associated with each phenotype were not driven by individuals in transition, we repeated all analyses in the subgroup of participants aged 10 years and older (N = 6,650). Comprehension phenotype assignments were retained from the clustering analysis of the full cohort, so that each phenotype was defined identically in both analyses. For each ability, a Pearson's chi-square test of independence was performed, and adjusted standardized residuals were evaluated using the same Bonferroni-corrected thresholds as in the main analysis. Construction items were excluded from this analysis because they were introduced into the parent report only recently, resulting in too few participants aged 10 years and older for reliable analysis.

| | Number of Participants | Percent of Total | Age, Mean(SD) | Percent Males |
|---|---|---|---|---|
| **Mild ASD** | 2122 | 31.9 | 13.1(2.8) | 70.6 |
| **Moderate ASD** | 2370 | 35.6 | 12.9(2.6) | 80.3 |
| **Severe ASD** | 2158 | 32.5 | 13.2(2.8) | 79.1 |
| **Total** | **6650** | **100.0** | **13.1(2.7)** | **76.8** |

Supplementary Table 6. Participants aged 10 years and older: demographic characteristics by ASD Severity. Participants’ diagnoses as reported by caregivers.

| | Comprehension Phenotypes | | | |
|---|---|---|---|---|
| | **Syntactic** | **Modifier** | **Command** | **Total** |
| **Number of participants** | 911 | 2963 | 2776 | **6650** |
| **Percent of Total** | 13.7 | 44.6 | 41.7 | 100 |
| **Age, Mean(SD)** | 13.0(2.7) | 13.0(2.7) | 13.2(2.8) | 13.1(2.7) |
| **Percent Male** | 72.3 | 75.8 | 79.4 | 76.8 |

Supplementary Table 7. Participants aged 10 years and older: demographic characteristics across the three comprehension phenotypes.

| | | **Comprehension Phenotypes** | | |
| --- | --- | --- | --- | --- |
| | | **Command** | **Modifier** | **Syntactic** |
| **Expressive Language Phenotypes** | **Nonspeaking** | **N = 1572 (56.6%)**<br>**z = 33.74** | N = 589 (19.9%)<br>z = –21.17 | N = 70 (7.7%)<br>z = –17.8 |
| | **Single-word** | N = 873 (31.4%)<br>z = –6.17 | **N = 1308 (44.1%)**<br>**z = 12.84** | N = 195 (21.4%)<br>z = –9.71 |
| | **Single- sentence** | N = 248 (8.9%)<br>z = –21.64 | **N = 861 (29.1%)**<br>**z = 12.66** | **N = 347 (38.1%)**<br>**z = 12.72** |
| | **Multi-sentence** | N = 83 (3%)<br>z = –14.2 | N = 205 (6.9%)<br>z = –4.92 | **N = 299 (32.8%)**<br>**z = 27.48** |

Supplementary Table 8. Participants aged 10 years and older: summary of associations between comprehension phenotypes and expressive language phenotypes. The association was highly significant, $\chi^2(6, N = 6,650) = 2017.86$, $p < 0.0001$. Each cell shows the number of participants, the percentage of participants within the corresponding comprehension phenotype (column percentage), and the adjusted standardized residual (z-score). A Bonferroni-corrected significance threshold for the adjusted standardized residual was $|z| \geq 2.87$, $\alpha_{adjusted} = 0.00417$. Z-values greater than 2.87 indicate that significantly more individuals were observed in a given cell than expected by chance (these cells are displayed in bold), whereas z-values less than −2.87 indicate that significantly fewer individuals were observed than expected by chance.

| | **Command** | **Modifier** | **Syntactic** |
| --- | --- | --- | --- |
| **Very true** | N = 436 (15.7%)<br>z = –18.76 | **N = 929 (31.4%)**<br>**z = 5.64** | **N = 490 (53.8%)**<br>**z = 18.76** |
| **Somewhat true** | N = 1076 (38.8%)<br>z = –0.71 | **N = 1275 (43%)**<br>**z = 5.64** | N = 260 (28.5%)<br>z = –7.13 |
| **Not true** | **N = 1264 (45.5%)**<br>**z = 18.65** | N = 759 (25.6%)<br>z = –11.25 | N = 161 (17.7%)<br>z = –10.49 |

Supplementary Table 9. Participants aged 10 years and older: summary of associations between comprehension phenotypes and general drawing propensity, including non-figurative drawing, assessed using the parent-report item: *[My child] Does drawing, coloring, art.* Response options were “Very true,” “Somewhat true,” and “Not true.” The association was highly significant, $\chi^2(4, N = 6,650) = 664.15$, $p < 0.0001$. Each cell shows the number of participants, the percentage of participants within the corresponding comprehension phenotype (column percentage), and the adjusted standardized residual (z-score). A Bonferroni-corrected significance threshold for the adjusted standardized residual was $|z| \geq 2.77$, $\alpha_{adjusted} = 0.0056$. Z-values greater than 2.77 indicate that significantly more individuals were observed in a given cell than expected by chance (these cells are displayed in bold), whereas z-values less than -2.77 indicate that significantly fewer individuals were observed than expected by chance.

| | Command | Modifier | Syntactic |
|---|---|---|---|
| **Very true** | N = 81 (2.9%)<br>z = –19.31 | N = 377 (12.7%)<br>z = 1.59 | **N = 341 (37.4%)**<br>**z = 25.4** |
| **Somewhat true** | N = 315 (11.3%)<br>z = –20.31 | **N = 998 (33.7%)**<br>**z = 16.78** | **N = 276 (30.3%)**<br>**z = 4.88** |
| **Not true** | **N = 2380 (85.7%)**<br>**z = 31.15** | N = 1588 (53.6%)<br>z = –15.99 | N = 294 (32.3%)<br>z = –21.55 |

Supplementary Table 10. Participants aged 10 years and older: summary of associations between comprehension phenotypes and figurative drawing assessed using the parent-report item: *[My child] Draws a VARIETY of RECOGNIZABLE images (objects, people, animals, etc.).* Response options were “Very true,” “Somewhat true,” and “Not true.” The association was highly significant, $\chi^2(4, N = 6{,}650) = 1397.32$, $p < 0.0001$. Each cell shows the number of participants, the percentage of participants within the corresponding comprehension phenotype (column percentage), and the adjusted standardized residual (z-score). A Bonferroni-corrected significance threshold for the adjusted standardized residual was $|z| \geq 2.77$, $\alpha_{adjusted} = 0.0056$. Z-values greater than 2.77 indicate that significantly more individuals were observed in a given cell than expected by chance (these cells are displayed in bold), whereas z-values less than -2.77 indicate that significantly fewer individuals were observed than expected by chance.

| | Command | Modifier | Syntactic |
|---|---|---|---|
| **Very true** | N = 22 (0.8%)<br>z = –15.5 | N = 150 (5.1%)<br>z = –3.48 | **N = 241 (26.5%)**<br>**z = 27.25** |
| **Somewhat true** | N = 104 (3.7%)<br>z = –22.68 | **N = 670 (22.6%)**<br>**z = 13.89** | **N = 270 (29.6%)**<br>**z = 12.45** |
| **Not true** | **N = 2650 (95.5%)**<br>**z = 28.99** | N = 2143 (72.3%)<br>z = –10.19 | N = 400 (43.9%)<br>z = –26.85 |

Supplementary Table 11. Participants aged 10 years and older: summary of associations between comprehension phenotypes and figurative drawing assessed using the parent-report item: *[My child] Can draw a NOVEL image following YOUR description (e.g. a three-headed horse).* Response options were “Very true,” “Somewhat true,” and “Not true.” The association was highly significant, $\chi^2(4, N = 6{,}650) = 1450.39$, $p < 0.0001$. Each cell shows the number of participants, the percentage of participants within the corresponding comprehension phenotype (column percentage), and the adjusted standardized residual (z-score). A Bonferroni-corrected significance threshold for the adjusted standardized residual was $|z| \geq 2.77$, $\alpha_{adjusted} = 0.0056$. Z-values greater than 2.77 indicate that significantly more individuals were observed in a given cell than expected by chance (these cells are displayed in bold), whereas z-values less than -2.77 indicate that significantly fewer individuals were observed than expected by chance.

| | Command | Modifier | Syntactic |
| --- | --- | --- | --- |
| **Very true** | N = 162 (5.8%)<br>z = –40.95 | **N = 1321 (44.6%)<br>z = 16.46** | **N = 773 (84.9%)<br>z = 34.95** |
| **Somewhat true** | **N = 1071 (38.6%)<br>z = –1.3** | **N = 1432 (48.3%)<br>z = 13.2** | N = 124 (13.6%)<br>z = –17.21 |
| **Not true** | **N = 1543 (55.6%)<br>z = 45.34** | N = 210 (7.1%)<br>z = –32.25 | N = 14 (1.5%)<br>z = –18.41 |

Supplementary Table 12. Participants aged 10 years and older: summary of associations between comprehension phenotypes and understanding of numbers assessed using the parent-report item: *[My child] Understands NUMBERS (i.e. two apples vs. three apples).* Response options were “Very true,” “Somewhat true,” and “Not true.” The association was highly significant, $\chi^2(4, N = 6,650) = 3172.48$, $p < 0.0001$. Each cell shows the number of participants, the percentage of participants within the corresponding comprehension phenotype (column percentage), and the adjusted standardized residual (z-score). A Bonferroni-corrected significance threshold for the adjusted standardized residual was $|z| \geq 2.77$, $\alpha_{adjusted} = 0.0056$. Z-values greater than 2.77 indicate that significantly more individuals were observed in a given cell than expected by chance (these cells are displayed in bold), whereas z-values less than -2.77 indicate that significantly fewer individuals were observed than expected by chance.

| | Command | Modifier | Syntactic |
| --- | --- | --- | --- |
| **Very true** | N = 151 (5.4%)<br>z = –31.69 | **N = 907 (30.6%)<br>z = 8.7** | **N = 633 (69.5%)<br>z = 32.87** |
| **Somewhat true** | N = 401 (14.4%)<br>z = –14.64 | **N = 1020 (34.4%)<br>z = 18.98** | N = 137 (15%)<br>z = –6.44 |
| **Not true** | **N = 2224 (80.1%)<br>z = 40.01** | N = 1036 (35%)<br>z = –23.66 | N = 141 (15.5%)<br>z = –23.18 |

Supplementary Table 13. Participants aged 10 years and older: summary of associations between comprehension phenotypes and ability to add small numbers assessed using the parent-report item: *[My child] Can perform simple arithmetic: 2 + 3 = ?.* Response options were “Very true,” “Somewhat true,” and “Not true.” The association was highly significant, $\chi^2(4, N = 6,650) = 2272.58$, $p < 0.0001$. Each cell shows the number of participants, the percentage of participants within the corresponding comprehension phenotype (column percentage), and the adjusted standardized residual (z-score). A Bonferroni-corrected significance threshold for the adjusted standardized residual was $|z| \geq 2.77$, $\alpha_{adjusted} = 0.0056$. Z-values greater than 2.77 indicate that significantly more individuals were observed in a given cell than expected by chance (these cells are displayed in bold), whereas z-values less than -2.77 indicate that significantly fewer individuals were observed than expected by chance.

| | Command | Modifier | Syntactic |
|---|---|---|---|
| **Very true** | N = 101 (3.6%)<br>z = –27.39 | **N = 658 (22.2%)**<br>**z = 5.4** | **N = 524 (57.5%)**<br>**z = 31.47** |
| **Somewhat true** | N = 223 (8%)<br>z = –17.53 | **N = 790 (26.7%)**<br>**z = 17.1** | N = 166 (18.2%)<br>z = 0.42 |
| **Not true** | **N = 2452 (88.3%)**<br>**z = 36.24** | N = 1515 (51.1%)<br>z = –17.94 | N = 221 (24.3%)<br>z = –26.05 |

Supplementary Table 14. Participants aged 10 years and older: summary of associations between comprehension phenotypes and ability to add larger numbers assessed using the parent-report item: *[My child] Can add larger numbers: 7 + 6 = ?* Response options were “Very true,” “Somewhat true,” and “Not true.” The association was highly significant, $\chi^2(4, N = 6{,}650) = 1902.5$, $p < 0.0001$. Each cell shows the number of participants, the percentage of participants within the corresponding comprehension phenotype (column percentage), and the adjusted standardized residual (z-score). A Bonferroni-corrected significance threshold for the adjusted standardized residual was $|z| \geq 2.77$, $\alpha_{adjusted} = 0.0056$. Z-values greater than 2.77 indicate that significantly more individuals were observed in a given cell than expected by chance (these cells are displayed in bold), whereas z-values less than -2.77 indicate that significantly fewer individuals were observed than expected by chance.

| | Command | Modifier | Syntactic |
|---|---|---|---|
| **Very true** | N = 93 (3.4%)<br>z = –29.2 | **N = 701 (23.7%)**<br>**z = 5.93** | **N = 562 (61.7%)**<br>**z = 33.3** |
| **Somewhat true** | N = 261 (9.4%)<br>z = –16.64 | **N = 838 (28.3%)**<br>**z = 17.68** | N = 153 (16.8%)<br>z = –1.69 |
| **Not true** | **N = 2422 (87.2%)**<br>**z = 37.42** | N = 1424 (48.1%)<br>z = –19.05 | N = 196 (21.5%)<br>z = –26.13 |

Supplementary Table 15. Participants aged 10 years and older: summary of associations between comprehension phenotypes and ability to subtract small numbers assessed using the parent-report item: *[My child] Can perform simple subtraction: 3 – 2 = ?* Response options were “Very true,” “Somewhat true,” and “Not true.” The association was highly significant, $\chi^2(4, N = 6{,}650) = 2076.45$, $p < 0.0001$. Each cell shows the number of participants, the percentage of participants within the corresponding comprehension phenotype (column percentage), and the adjusted standardized residual (z-score). A Bonferroni-corrected significance threshold for the adjusted standardized residual was $|z| \geq 2.77$, $\alpha_{adjusted} = 0.0056$. Z-values greater than 2.77 indicate that significantly more individuals were observed in a given cell than expected by chance (these cells are displayed in bold), whereas z-values less than -2.77 indicate that significantly fewer individuals were observed than expected by chance.

| | **Command** | **Modifier** | **Syntactic** |
|---|---|---|---|
| **Very true** | N = 75 (2.7%)<br>z = –23.86 | N = 486 (16.4%)<br>z = 2.73 | **N = 441 (48.4%)**<br>**z = 30.28** |
| **Somewhat true** | N = 143 (5.2%)<br>z = –18.67 | **N = 657 (22.2%)**<br>**z = 15.34** | **N = 180 (19.8%)**<br>**z = 4.6** |
| **Not true** | **N = 2558 (92.1%)**<br>**z = 33.13** | N = 1820 (61.4%)<br>z = –14.02 | N = 290 (31.8%)<br>z = –27.25 |

Supplementary Table 16. Participants aged 10 years and older: summary of associations between comprehension phenotypes and ability to subtract larger numbers assessed using the parent-report item: *[My child] Can subtract larger numbers: 15 – 7 = ?* Response options were “Very true,” “Somewhat true,” and “Not true.” The association was highly significant, $\chi^2(4, N = 6,650) = 1671.2$, $p < 0.0001$. Each cell shows the number of participants, the percentage of participants within the corresponding comprehension phenotype (column percentage), and the adjusted standardized residual (z-score). A Bonferroni-corrected significance threshold for the adjusted standardized residual was $|z| \geq 2.77$, $\alpha_{adjusted} = 0.0056$. Z-values greater than 2.77 indicate that significantly more individuals were observed in a given cell than expected by chance (these cells are displayed in bold), whereas z-values less than -2.77 indicate that significantly fewer individuals were observed than expected by chance.

| | **Command** | **Modifier** | **Syntactic** |
|---|---|---|---|
| **Very true** | N = 58 (2.1%)<br>z = –22.21 | N = 395 (13.3%)<br>z = 1.04 | **N = 402 (44.1%)**<br>**z = 30.35** |
| **Somewhat true** | N = 98 (3.5%)<br>z = –16.09 | **N = 478 (16.1%)**<br>**z = 12.7** | **N = 139 (15.3%)**<br>**z = 4.73** |
| **Not true** | **N = 2620 (94.4%)**<br>**z = 29.24** | N = 2090 (70.5%)<br>z = –10.08 | N = 370 (40.6%)<br>z = –27.37 |

Supplementary Table 17. Participants aged 10 years and older: summary of associations between comprehension phenotypes and ability to multiply small numbers assessed using the parent-report item: *[My child] Can perform simple multiplication: 2 × 2 = ?* Response options were “Very true,” “Somewhat true,” and “Not true.” The association was highly significant, $\chi^2(4, N = 6,650) = 1458.87$, $p < 0.0001$. Each cell shows the number of participants, the percentage of participants within the corresponding comprehension phenotype (column percentage), and the adjusted standardized residual (z-score). A Bonferroni-corrected significance threshold for the adjusted standardized residual was $|z| \geq 2.77$, $\alpha_{adjusted} = 0.0056$. Z-values greater than 2.77 indicate that significantly more individuals were observed in a given cell than expected by chance (these cells are displayed in bold), whereas z-values less than -2.77 indicate that significantly fewer individuals were observed than expected by chance.

| | **Command** | **Modifier** | **Syntactic** |
| --- | --- | --- | --- |
| **Very true** | N = 54 (1.9%)<br>z = –18.73 | N = 294 (9.9%)<br>z = –0.52 | **N = 326 (35.8%)**<br>**z = 27.61** |
| **Somewhat true** | N = 71 (2.6%)<br>z = –15.7 | **N = 404 (13.6%)**<br>**z = 11.53** | **N = 130 (14.3%)**<br>**z = 5.84** |
| **Not true** | **N = 2651 (95.5%)**<br>**z = 25.8** | N = 2265 (76.4%)<br>z = –8.02 | N = 455 (49.9%)<br>z = –25.41 |

Supplementary Table 18. Participants aged 10 years and older: summary of associations between comprehension phenotypes and ability to multiply larger numbers assessed using the parent-report item: *[My child] Can multiply larger numbers: 6 × 7 = ?* Response options were “Very true,” “Somewhat true,” and “Not true.” The association was highly significant, $\chi^2(4, N = 6,650) = 1188.13$, $p < 0.0001$. Each cell shows the number of participants, the percentage of participants within the corresponding comprehension phenotype (column percentage), and the adjusted standardized residual (z-score). A Bonferroni-corrected significance threshold for the adjusted standardized residual was $|z| \geq 2.77$, $\alpha_{adjusted} = 0.0056$. Z-values greater than 2.77 indicate that significantly more individuals were observed in a given cell than expected by chance (these cells are displayed in bold), whereas z-values less than -2.77 indicate that significantly fewer individuals were observed than expected by chance.

| | Command | Modifier | Syntactic |
|---|---|---|---|
| **Very true** | N = 941 (33.9%)<br>z = –10.88 | **N = 1341 (45.3%)**<br>**z = 5.32** | **N = 489 (53.7%)**<br>**z = 7.91** |
| **Somewhat true** | **N = 1246 (44.9%)**<br>**z = 4.59** | N = 1237 (41.7%)<br>z = 0.21 | N = 284 (31.2%)<br>z = –6.88 |
| **Not true** | **N = 589 (21.2%)**<br>**z = 8.32** | N = 385 (13%)<br>z = –7.3 | N = 138 (15.1%)<br>z = –1.37 |

Supplementary Table 19. Participants aged 10 years and older: summary of associations between comprehension phenotypes and imitative behavior assessed using the parent-report item: *[My child] Does not imitate.* Response options were “Very true,” “Somewhat true,” and “Not true.” To ensure consistency of presentation, this reverse-scored item was inverted and is reported throughout this paper as *[My child] imitates*. Responses were recorded accordingly, with the original “Not true,” “Somewhat true,” and “Very true” becoming “Very true,” “Somewhat true,” and “Not true,” respectively. The association was highly significant, $\chi^2(4, N = 6,650) = 171.46$, $p < 0.0001$. Each cell shows the number of participants, the percentage of participants within the corresponding comprehension phenotype (column percentage), and the adjusted standardized residual (z-score). A Bonferroni-corrected significance threshold for the adjusted standardized residual was $|z| \geq 2.77$, $\alpha_{adjusted} = 0.0056$. Z-values greater than 2.77 indicate that significantly more individuals were observed in a given cell than expected by chance (these cells are displayed in bold), whereas z-values less than -2.77 indicate that significantly fewer individuals were observed than expected by chance.

| | Command | Modifier | Syntactic |
|---|---|---|---|
| **Very true** | N = 35 (1.3%)<br>z = –18.43 | N = 234 (7.9%)<br>z = –2.43 | **N = 319 (35%)**<br>**z = 29.95** |
| **Somewhat true** | N = 275 (9.9%)<br>z = –22.74 | **N = 1015 (34.3%)**<br>**z = 17.61** | N = 304 (33.4%)<br>z = 7.15 |
| **Not true** | **N = 2466 (88.8%)**<br>**z = 31.82** | N = 1714 (57.8%)<br>z = –14.54 | N = 288 (31.6%)<br>z = –24.62 |

Supplementary Table 20. Participants aged 10 years and older: summary of associations between comprehension phenotypes and pretend play. A propensity for pretend play was assessed using the parent-report item: *[My child] engages in a VARIETY of make-believe activities (such as: playing house, playing with toy soldiers, building forts and castles, etc.).* Response options were “Very true,” “Somewhat true,” and “Not true.” The association was highly significant, $\chi^2(4, N = 6,650) = 1686.36$, $p < 0.0001$. Each cell shows the number of participants, the percentage of participants within the corresponding comprehension phenotype (column percentage), and the adjusted standardized residual (z-score). A Bonferroni-corrected significance threshold for the adjusted standardized residual was $|z| \geq 2.77$, $\alpha_{adjusted} = 0.0056$. Z-values greater than 2.77 indicate that significantly more individuals were observed in a given cell than expected by chance (these cells are displayed in bold), whereas z-values less than -2.77 indicate that significantly fewer individuals were observed than expected by chance.
